# A neural clock underlying an auditory memory

**DOI:** 10.64898/2026.12.10.772944

**Authors:** Andrew H. Bahle, Ila Fiete, Michale S. Fee

## Abstract

Songbirds acquire their songs through a process reminiscent of speech acquisition in humans^1–5^; juveniles form a memory of an adult tutor’s song and gradually refine their own vocalizations to produce a song imitation. However, the mechanisms underlying the formation of this memory and its recall during vocal practice are unknown. During adult production of this imitation, neurons in a premotor nucleus HVC produce sparse sequences of activity^6–8^ and focal cooling of this region slows the produced song^9^, suggesting that HVC functions as a motor clock. In addition to its role during motor production however, HVC also has a critical though unknown role in the formation of the tutor song memory^10–13^. Here we hypothesize that HVC also acts as a clock for the auditory tutor memory. We first test a critical prediction of this framework: that focal cooling of HVC during tutoring will lead to a sped-up tutor song memory. Indeed, transient cooling during tutoring was associated with faster imitation of the tutor song, consistent with this prediction. We then recorded neurons in HVC during tutoring and found that auditory evoked activity formed sparse sequences and became more tutor song selective after tutoring. Finally, we use a computational model to show that Hebbian learning during tutoring explains the effect of cooling, as well as the emergence of selectivity in a circuit that stores a memory of the tutor song as a negative image. This work gives insight into the mechanism by which temporally structured memories are formed and recalled in neural circuits.

## Main

In social species, imitation is a powerful strategy that allows animals to learn not only from their own experience, but from the collective experiences of other individuals. Male zebra finches (*Taeniopygia guttata*) use imitation to learn their stereotyped courtship song through a series of stages^1–5^: first, a young male bird hears the song of a tutor and stores a memory of the tutor song (called the template); the young bird then compares its own variable practice vocalizations to the memorized tutor song, gradually refining its vocalization to produce its own mature imitation.

During production of mature song, neurons in the pre-motor nucleus HVC produce a sequence of ultra-sparse activity tiling the song^6–8^, perhaps produced by chains of synaptically connected neurons within this region. In support of this view, focal cooling in HVC slows the progression of song uniformly, by slowing biophysical processes including the speed of axonal propagation and synaptic integration^14–16^. This combination of intrinsic dynamics and a sparse representation of time has led to the analogy that HVC serves as a clock underlying the timing of song production^7–9,17^.

Notably, several lines of evidence suggest that HVC is also critical for song imitation: HVC exhibits auditory responses selective for the tutor song or the bird’s own song^12,18–22^; song imitation is impaired by disruptions of plasticity in HVC during tutoring^10,13^; a single day of tutoring is sufficient to stabilize the turnover of spines in HVC^23^ and induces a dramatic reorganization of HVC excitatory and inhibitory synapses^24^. Furthermore, lesions of an auditory input to HVC prevent imitation, and optogenetic stimulation of this pathway can act as an artificial tutor song stimulus^25^. Finally, HVC’s projection to auditory areas is necessary during vocal practice for successful imitation^10,17,26–28^. Together, these observations suggest that HVC may play a role in the formation of the auditory memory of the tutor song. This song memory could then be used to compute observed error signals^29–31^ via comparison with auditory feedback^17,26,32^.

Here we develop and test a model for the storage and recall of the tutor memory. We start by testing the key hypothesis that circuit dynamics in HVC function as a clock for the storage and recall of this memory. We then examine the neural activity in HVC during tutoring to reveal the temporal basis underlying this clock function. In the end, our framework explains the myriad observations described above and provides a unified picture of the role of HVC in auditory template storage, recall, and adult song production.

We test the idea that HVC acts as a clock for the memory of the tutor song using focal cooling of HVC during tutoring. This approach is inspired by analogy to changing the speed of the motor in an old-fashioned tape recorder. Cooling HVC during singing slows the song^9^, analogous to slowing the motor of the tape recorder during *playback*. However, if you slow the motor of a tape recorder during *recording*, and then play back the tape at normal speed, the playback will sound sped-up. Thus, by analogy, we predict that cooling HVC selectively during tutor exposure (i.e. during ‘*recording*’) will result in a sped-up imitation (‘*playback’*) of the tutor song.

### Cooling HVC during tutoring

To test the effect of HVC cooling on song imitation, we manipulated HVC temperature in naïve juvenile birds as they were tutored by an adult male (Fig. 1a-d). Birds were surgically affixed with a thermo-electric cooling device^9,33,34^ allowing real-time bilateral control of HVC temperature using PID feedback (Proportional-Integral-Derivative, Extended Data Fig. 1). Birds were tutored by a live male bird for 1 hour each day for 2-14 days (tutoring phase, see Methods). During this 1 hour period, HVC was cooled to a pre-defined temperature that varied across subjects, but remained consistent for each bird. Outside of this 1-hour period, HVC was maintained at a constant temperature of 41°C during the day, and 37°C at night, in line with previous chronic measurements of HVC temperature^35^. Control birds were also affixed with the cooling device, however HVC was maintained at 41°C during tutoring. In a small number of additional birds HVC was also mildly heated during tutoring. Following the end of the tutoring phase of the experiment (Fig. 1c), the cooling device was removed and birds were placed in an acoustically isolated chamber until they reached maturity (90 days post hatch, dph), at which point their imitations were evaluated.

**Fig. 1.**
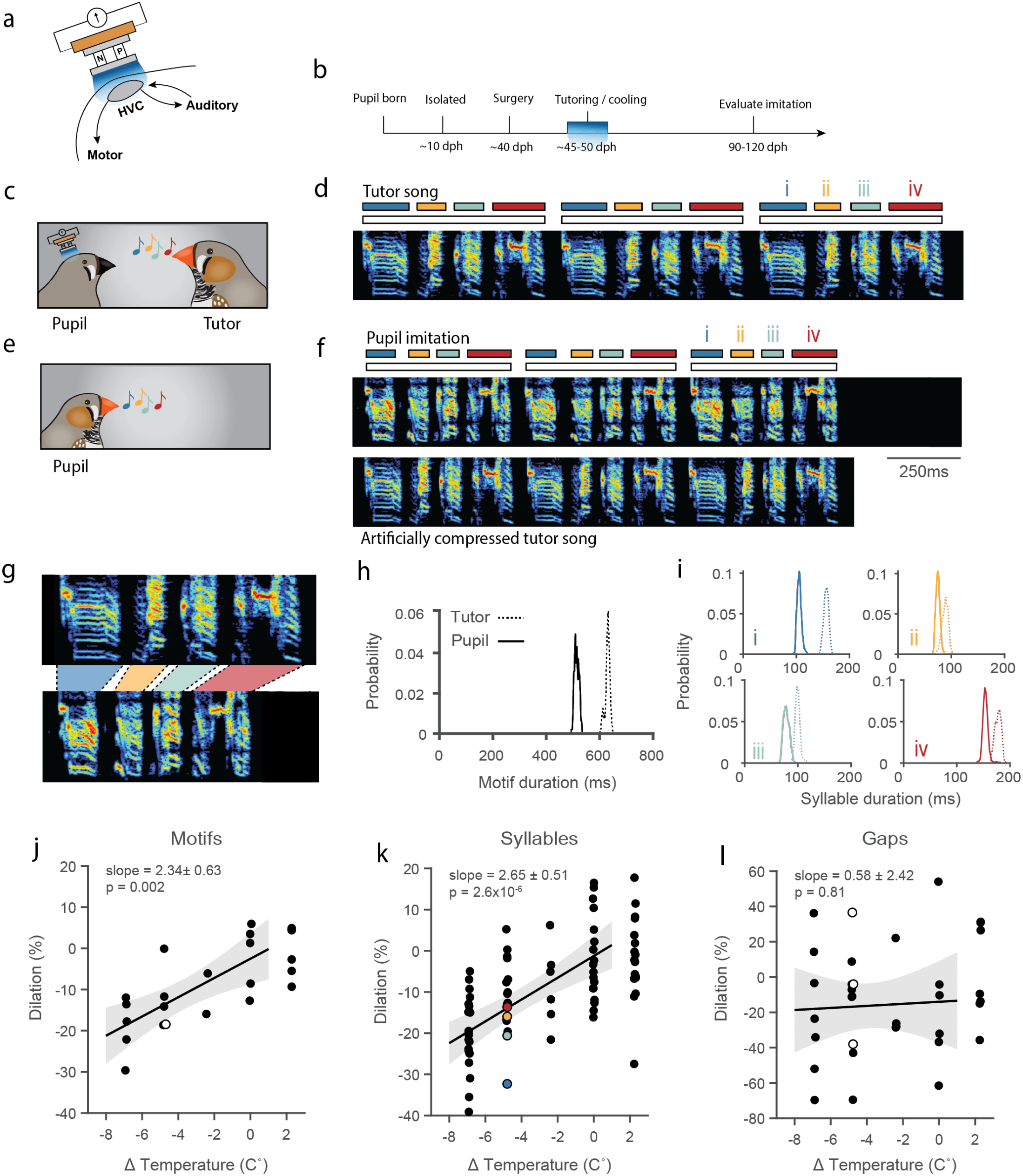
Focal cooling leads to a temporally compressed song imitation. **a**, Schematic showing cooling over HVC, as well as bidirectional interactions between HVC and auditory brain areas. **b**, Experimental timeline of cooling experiments. Cooling was only applied to HVC during tutoring. **c**, Cooling/tutoring phase (∼1-2 weeks): (left) HVC is cooled by ∼5 degrees C for 1 hour per day while the pupil is tutored. **d**, Example spectrogram of tutor song. Roman numerals (top right) indicate syllable identity. After the tutoring phase, the cooling device is removed and the juvenile practices its song in isolation from the tutor. **e**, Adult song phase: pupil produces a mature imitation without cooling applied to HVC. **f**, Example spectrogram of a pupil imitation (top) with tutor song spectrogram artificially compressed to match pupil song (bottom). Motif and syllable segmentations shown above example spectrograms. **g**, Example tutor motif (top) and pupil motif (bottom) from panels d and f. **h**, Motif duration distributions for tutor song (dotted line, from song shown in d), and the corresponding imitated pupil motif (solid line, from song shown in **f**, top.) **i**, Duration distributions for all four tutor syllables (dotted lines, from bird in **c**) and corresponding imitations produced by the pupil (solid lines, from bird in d). Color and Roman numerals indicate syllable identity as in d and f. **j**, Scatter plot and regression showing the dilation of imitated song motif fragments as a function of HVC cooling during tutoring (negative dilation indicates song compression, or speed-up.) Linear fit does not include heating data (slope is 2.34 ± 0.63% °C^−1^, *t* − *test, p* = 0.002, n = 17 birds, white dot indicates data from panels d and f) **k**, Scatter plot and regression showing dilation of imitated syllables as a function of HVC cooling during tutoring (slope is *2*.*6*5 ± *0*.*5*1 *°C*^−*1*^, *t* − *test, p* = 2.6 × 10^−6^), n=64 syllables in 27 birds, colored dots indicate data from panels e and g). **l**, Silent gaps between imitated syllables did not show significant compression from HVC cooling (0.58 ± 2.42 °C^−1^, *t* − *test, p* = 0.81, white dots indicate gaps between syllables shown in d and f).

Juvenile birds that underwent HVC cooling during tutoring produced song imitations as reliably as control birds (Extended Data Fig. 2) but these imitations showed striking temporal compression compared to the tutor song (Fig. 1 d,f,g). We first analyzed the effect of temperature on imitated motifs (i.e. two or more syllables imitated in the correct order). Motif compression was quantified using dilation^9^, i.e. fractional change in the duration of the imitated motif relative to the duration of the corresponding elements in the tutor song (see methods, Fig. 1h,j). Negative dilation corresponds to a compression of imitated song elements. A linear regression between motif dilation and HVC temperatures during tutoring revealed a significant relationship (*2*.*34* ± *0*.*63% °C*^−*1*^, *two sided t* − *test, p* = 0.002, n = 17 motifs in 17 birds), with tutoring temperatures cooler than 41*°C* yielding progressively faster imitations on average.

Next, we asked if there were systematic effects of temperature on the speed of imitation at the level of individual syllables and gaps that comprise the song motif (Fig. 1i,k-l). We computed the dilation for each imitated syllable and performed a regression between syllable dilation and HVC temperature (Fig. 1k). We again observed a significant relationship between HVC temperature during tutoring and the dilation of imitated syllable durations (*2*.*65* ± *0*.*51% °C*^−*1*^, n = 62 syllables in 27 birds, linear mixed effects model with bird identity as a random effect, *p* = 2.6 × 10^−6^). In the case of gaps (silences between all pairs of correctly ordered, imitated syllables, Fig. 1l), the relationship between HVC temperature and dilation was not statistically significant (n = 28 gaps in 23 birds,0.58 ± 2.42% °C^−1^, linear mixed-effects model with bird identity as a random effect, *two sided t* − *test, p* = 0.81). A comparison of the effect of temperature on the integrated total syllable and gap durations within each motif again confirms a strong effect on syllable dilation but no significant effect on gap dilation (Extended Data Fig. 3). This is consistent with prior studies indicating that durations of tutor syllables are precisely imitated while the duration of gaps are not^36,37^. Taken together, these findings show that HVC cooling during tutoring compresses the imitation of motifs and syllables, and suggest that gaps may not be affected.

As in our tape recorder analogy, cooling HVC during *tutoring* leads to faster imitations of syllables (*2*.*65* ± *0*.*51% °C*^−*1*^), while cooling HVC during *singing* has the opposite effect, slowing syllable production (−*2*.*88* ± *0*.*12% °C*^−*1*9^). The magnitudes of these opposing effects are not significantly different (z-test for difference in regression coefficient magnitudes^38,39^, z = -0.86, p = 0.39), suggesting that the same biophysical mechanism in HVC underlies both effects.

We also quantified the effect of cooling on the fine temporal structure of imitations. Using a dynamic time warping algorithm known as the Edit Distance on Real sequences (EDR)^40^, we obtained optimal alignments between tutor songs and imitations based on the Euclidean distance between their spectral features (see methods, Extended Data Fig. 4). This analysis revealed that fine spectro-temporal structure within syllables was compressed by HVC cooling by an amount similar to overall syllable durations (*2*.*77* ± *0*.*56% °C*^−*1*^, *LME model, p* < 10^−5^, n = 62 syllables in 27 birds). This compression was approximately uniform throughout motifs and syllables, with syllables exhibiting a median deviation from linear warping of only 2.46ms.

### HVC sequences during tutoring

The observed effect of HVC cooling on song imitation suggests that HVC plays a role in storing the temporal structure of the tutor song memory. How might activity in HVC during tutoring support this function? We performed high-throughput recordings using Neuropixels probes^41,42^ in juvenile birds during presentation of the tutor song (n = 3407 units in 20 birds; see methods, Extended Data Fig. 5) and observed auditory-responsive neurons in HVC, as previously reported^12,18,19,21,43,44^. We found that both putative excitatory (n = 2486) and putative inhibitory (n = 921) neurons were tutor responsive and exhibited brief episodes of elevated activity, which we refer to as firing fields (Fig. 2c,d, see methods). Putative excitatory neurons were sparsely active as a population, with 26% showing tutor-evoked fields (Fig. 2g, excitatory field widths: mode 20-25 ms, mean 28.9 ms, std 13.9 ms). Responsive units typically exhibited a single field (one field: 70.3%, two fields: 21%). Together, these neurons formed a sequence that spanned the entire tutor song motif (Fig. 2e), reminiscent of the sequential firing observed in adult HVC during singing^7,8^. In contrast, putative inhibitory units responded more densely to the tutor song, with 80.2% having 2 or more fields (Fig. 2d,e,h), again similar to the firing patterns of interneurons observed during singing^6,8,45^. Note that both excitatory and inhibitory populations showed increased field density immediately following syllable onsets and offsets (onset peak latency 25-30ms, offset peak latency 5-10ms, Fig. 2i-j).

**Fig. 2.**
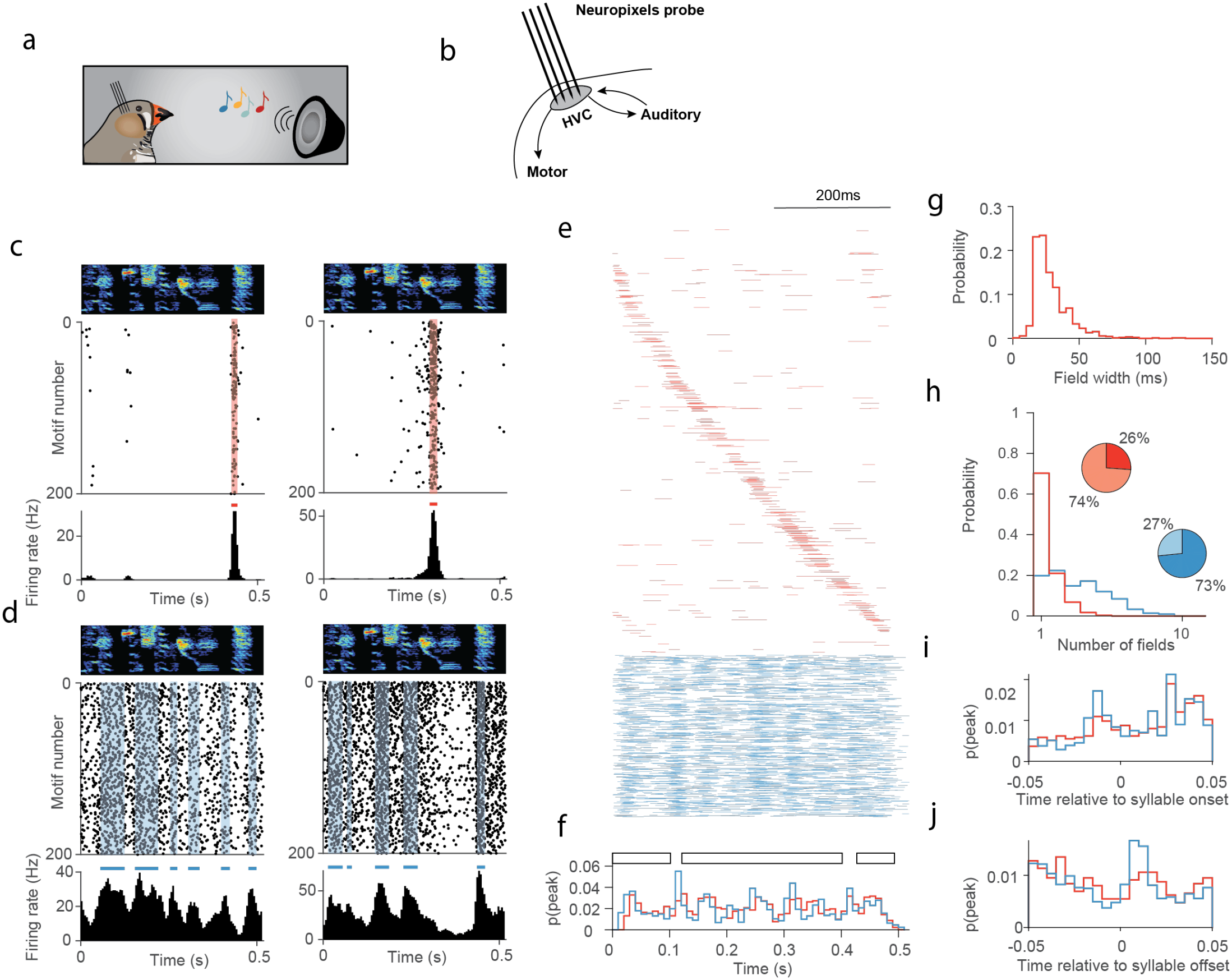
Sparse sequences in HVC during tutoring. **a**, Recordings made during tutor song exposure. **b**, Diagram of HVC recording with Neuropixels probes showing bidirectional interactions of HVC with auditory areas. **c**, Raster plots and PSTH of auditory response of two putative excitatory units recorded during tutor song exposure. Top: tutor song spectrogram. Firing fields (see methods) shown with red shading (raster plot) and red bar (above PSTH). **d**, Two example putative inhibitory units (analogous to panel c). **e**, Firing fields for all recorded HVC neurons (n = 3407 units) in 20 birds. Fields for putative excitatory units shown in red and sorted by the time of peak firing rate. Fields for putative inhibitory units shown in blue. **f**, Histogram showing field density throughout the motif for putative excitatory units (red) and inhibitory units (blue). Tutor syllable boundaries shown above for reference. **g**, Distribution of field widths for putative excitatory units (mode 20-25 ms). **h**, Histograms showing number of fields (not including zero) for putative excitatory (red) and inhibitory (blue) units. Pie charts show the fraction of overall neurons in each subtype that had at least one peak (26% of excitatory units had tutor evoked firing rate peaks and 73% of inhibitory neurons). **i,j**, Activity field density histograms from panel f, aligned to syllable onset (i) or syllable offset (j).

After observing these responses to tutor song in head-fixed juveniles, we wondered whether similar patterns of activity were present in HVC of freely moving birds during naturalistic tutoring in which the pupil interacts with a live male bird. We therefore recorded from putative excitatory HVC neurons (see methods) for 1 week in 5 juvenile male birds using head-mounted miniscopes and virally expressed GCaMP6f in freely moving juvenile birds as they were tutored by a live male. These birds also exhibited sparse sequential activation throughout the tutor song similar to activity observed in our electrophysiological recordings. (example birds shown in Extended Data Fig. 6).

Are song-evoked sequences in HVC present from the first day of exposure to the tutor song, or do they develop as a result of tutor experience? To test this we recorded from HVC in naïve juvenile male birds, reared in isolation, while presenting songs from our colony (including the tutor song used in Fig. 2). Recordings were carried out using Neuropixels probes (n = 438 neurons in 5 birds, Fig. 3), and separately using functional calcium imaging (Extended Data Fig. 6). We found that putative excitatory neurons in HVC exhibited sparse sequential firing to all presented songs on the first exposure (Fig 3a, Extended Data Fig. 6f-g). Each song evoked a distinct sequence of activity (Fig. 3b), with partially overlapping populations of neurons (Fig. 3c-d). Together, our data suggest that HVC in naïve juvenile birds encodes all potential tutor songs with a unique, sequential code that does not depend on prior song experience.

**Fig. 3.**
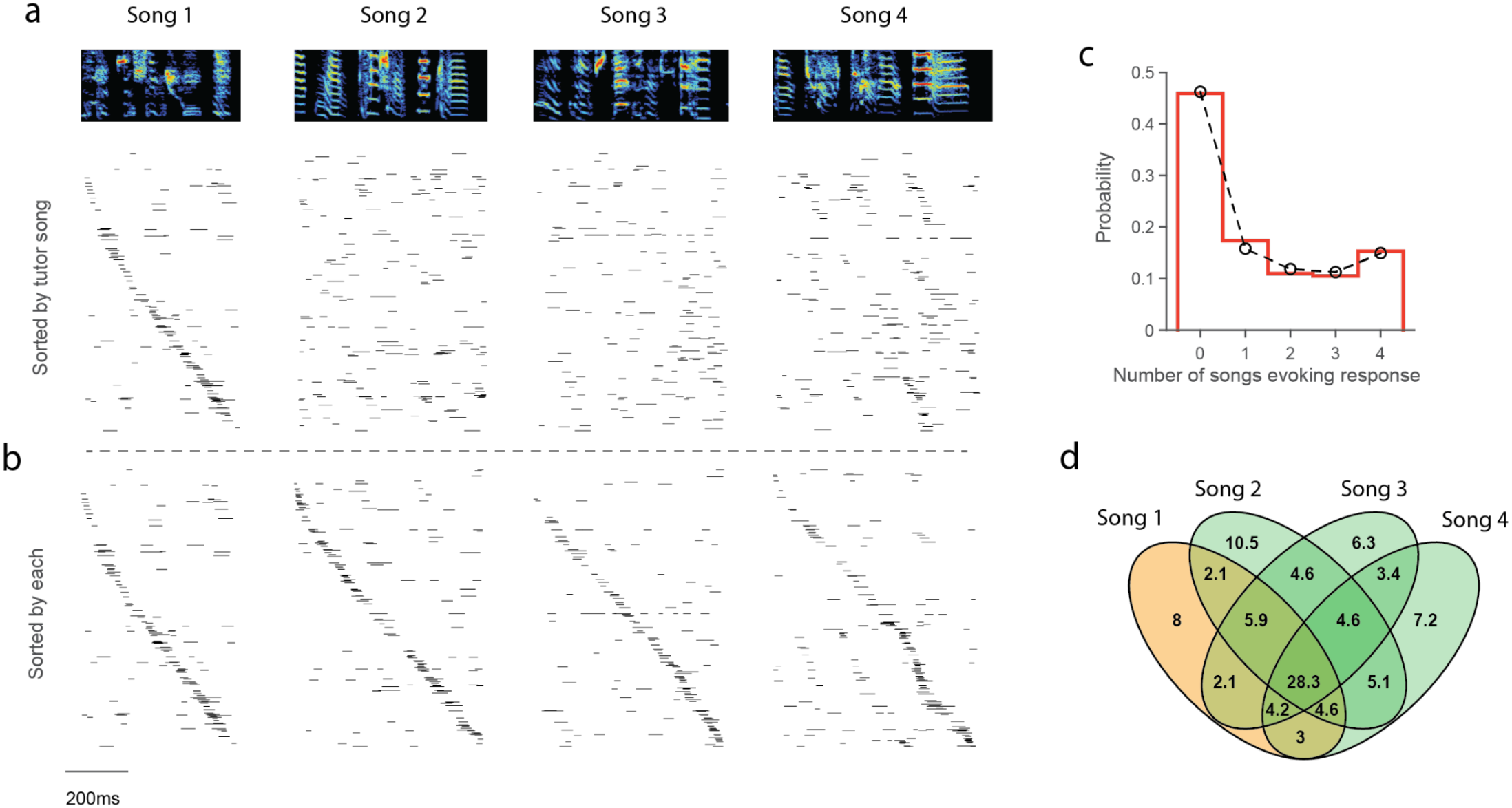
Sequences are present in HVC on the first exposure to a tutor song in naïve, isolate birds. **a**, HVC firing fields in putative excitatory neurons recorded in naïve isolate birds (n = 438 neurons in 5 birds) for four different songs. Firing fields are sorted according to peak activity during song 1. **b**, The same HVC firing fields shown in panel a, here sorted separately for each individual song. Individual neurons responded to zero, one or multiple songs. **c**, Histogram showing the number of songs to which excitatory neurons responded. Most neurons responded to zero songs; few neurons responded to all four songs. Dotted line shows fit with a beta-binomial distribution (α = 0.46, β = 0.16). **d**, Venn diagram depicting putative excitatory units with fields in at least one song and their patterns of overlap across the four different song stimuli. Numbers (%) indicate the fraction of neurons with firing fields for each combination of songs.

### Emergence of tutor song selectivity

Given that sequences were already present in HVC from the first exposure to the tutor song, we next investigated whether repeated experience with the tutor song modifies this representation. Previous work has suggested that tutor exposure leads to the development of HVC tutor song selectivity in juvenile birds^12,18,19,43,46^. We quantified this effect at the level of identified excitatory and inhibitory populations by comparing auditory responses to the four songs (described above) in naïve birds and in birds that had been tutored for five consecutive days (see methods). Tutoring led to an increase in HVC selectivity for the tutor song, relative to other songs. Specifically, in naïve birds, most neurons fired at similar mean firing rates across all four songs (Fig. 4a,c-e) while in tutored birds, many neurons developed highly tutor-selective responses (Fig. 4b,f-h). These selective neural responses were either positively selective (Fig. 4f) i.e. firing more for the tutor song relative to the control songs, or negatively selective (Fig. 4g) i.e. exhibiting suppressed activity during the tutor song relative to control songs.

**Fig. 4.**
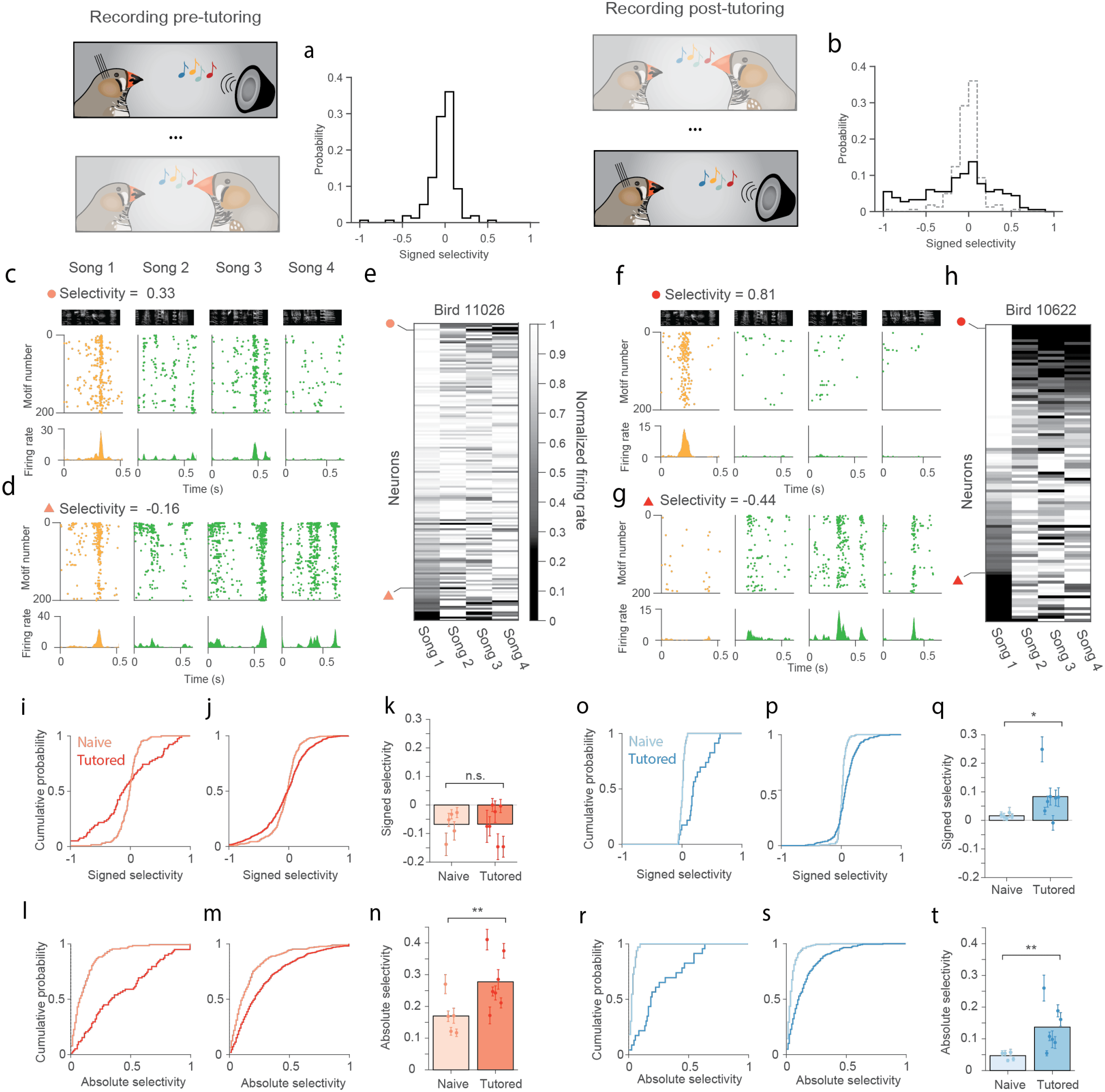
Emergence of tutor selectivity in HVC. **a**, Distribution of selectivity of HVC neurons to playback of the tutor song in an example naïve bird (before tutoring). **b**, Same as for panel a, but for an example bird after 5 days of tutoring (data from panel a shown with dotted line). Note the emergence of neurons with greater positive and negative selectivity after tutoring. **c,d**, Raster plots and PSTHs of auditory responses to song stimuli (orange: tutor song, green: control songs), from the untutored bird in a. **e**, Heat map showing the normalized average firing rates evoked by each song stimulus for all neurons recorded in this untutored bird (n=161 neurons, white is higher firing rate). Rows sorted by tutor song selectivity (positive selectivity at top, negative selectivity at bottom). **f-g**, Same as for c-d but for the tutored bird in b (n=101 neurons). Raster plots in c,d and f,g, show highly positively and negatively selective neurons recorded in example birds (red circle and triangle indicate location of these neurons in the heatmap). Note the higher selectivity of neurons in the tutored bird (f,g). **h**, Heat map showing the normalized average firing rates evoked by each song stimulus for each neuron recorded in the tutored bird. **i**, Cumulative probability distributions for the signed selectivity scores of all putative excitatory neurons recorded the example naïve bird (n=128 neurons, pale red) and tutored bird (n=78 neurons, dark red) shown above (a-h). **j**, Cumulative probability distributions of putative excitatory neurons pooled across naïve (n=483 neurons in 5 birds, pale red) and tutored (n=764 neurons in 7 birds, dark red) birds. **k**, Mean signed selectivity scores for putative excitatory neurons in each individual bird (+/-standard error). Bars indicate overall group means. No significant difference is observed (Linear mixed effect model (LME), p=0.74). **l-n**, A significant difference is observed for absolute selectivity (LME p=0.009). **o-q**, same as i-k but for signed selectivity of putative inhibitory neurons in the same set of birds. **o**, for naïve bird n=33 neurons for tutored bird n=23 neurons. **p-q**, for naïve birds, n=175 neurons in 5 birds and for tutored birds n=229 neurons in 7 birds (LME, p=0.035). **r-t**, same as l-n but for absolute selectivity of putative inhibitory neurons (LME, p=0.0016).

We quantified this effect at the population level using a signed measure of neural selectivity (positive values indicate a firing rate preference for the tutor song and negative values indicate a suppression for the tutor song, see methods), as well as the absolute value of this measure (absolute selectivity). For putative excitatory units, we observed an approximately symmetric increase in the number of positively and negatively selective neurons in tutored birds, corresponding to a flattening of the cumulative distribution (Fig. 4i,j; pale red, naïve birds; dark red, tutored birds). As a consequence of this symmetry there was no difference in the mean signed selectivity between naïve and tutored birds (Fig. 4k, linear mixed effect model with bird identity as a random effect, n.s. p = 0.74). However, the mean absolute selectivity was significantly larger in tutored birds relative to naïve birds (Fig. 4 l-n, linear mixed effect model, p = 0.009). In contrast to putative excitatory neurons, putative inhibitory neurons became more positively selective for the tutor song, showing a significant increase in both signed selectivity (Fig. 4o-q, LME, p = 0.035) and absolute selectivity (Fig. 4r-t; LME, p = 0.0016). Thus, tutoring experience enhances HVC selectivity for the tutor song, producing symmetric populations of positively and negatively tutor selective excitatory neurons and a positively selective population of inhibitory neurons.

### A mechanistic circuit model of HVC function

We next formulated a mechanistic circuit model by which HVC acts as a temporal basis with internal dynamics—a clock—underlying the tutor auditory memory (Fig. a-d). Our model incorporates two phases of song learning: 1) storage of the timing and content of the auditory memory during tutoring (Fig. 5a-c), and 2) recall of the auditory memory during vocal practice (Fig. 5d). In the tutoring phase, sequential auditory inputs drive sparse sequences of activity in HVC (Fig. 5a), as observed in our recordings. Hebbian learning leads to the development of a synaptic chain between these neurons (Fig. 5b). In addition, this sparse HVC sequence acts as a content-free temporal basis, while the content of the auditory memory is stored as a negative image via plasticity in the HVC projection to an auditory cortical region (e.g. Avalanche^11,47^, Fig. 5c). Finally, during the practice phase (i.e. during singing), this chain replays via internal HVC dynamics (Fig. 5d). The auditory negative image circuit formed in the tutoring phase then automatically produces a temporally specific error signal by comparing the content of the ongoing vocalization with the auditory memory. This signal could then be transmitted downstream giving rise to the error responses observed in a song evaluation pathway that includes VTA^29–31,48,49^ (Fig. 5d).

**Fig. 5.**
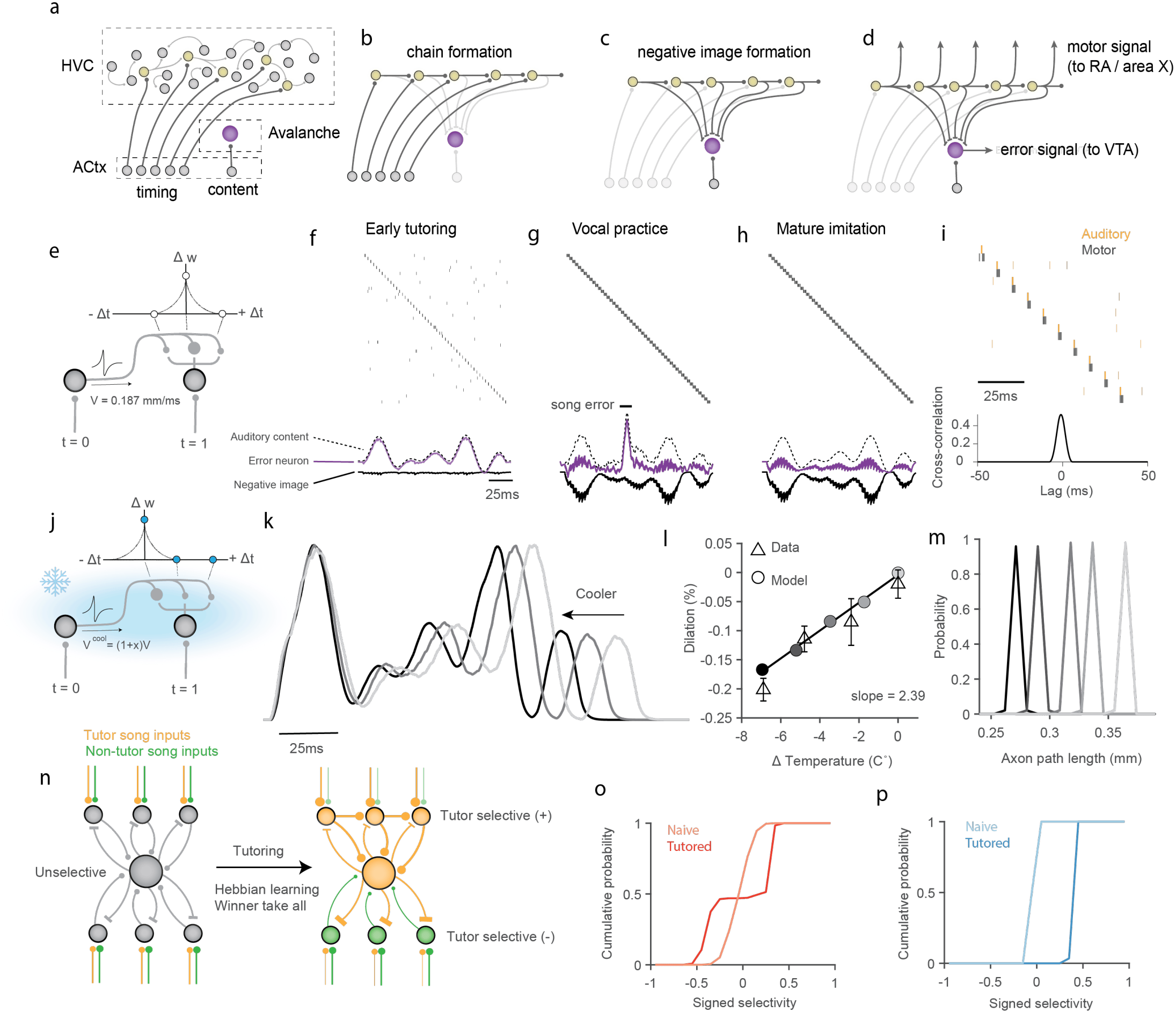
A model of sequential memory formation. Circuit model for how HVC acts as a clock for storage and recall of a tutor song memory. **a**, Diagram showing an initial random state of the HVC network prior to tutoring. Auditory inputs drive sparse sequential firing in a subset of HVC neurons. (later times at right) **b**, Hebbian plasticity produces a chain of connected neurons in HVC. **c**, An error neuron in auditory cortex (possibly Avalanche) receives tutor auditory feature input (excitatory) and anti-Hebbian learning stores a memory of this input at an effective inhibitory HVC projection (e.g. by driving local inhibitory interneurons). This memory is a negative image of the tutor song content at each moment in time. After storage of this memory the ‘error’ neuron no longer responds to the tutor song. **d**, During song practice, the chain of connected HVC neurons is reactivated and runs autonomously, producing a vocalization, and recalling the negative image. Mismatches between practice vocalizations and the tutor song are automatically detected by the ‘error’ neuron. **e**, Before tutoring, HVC neurons are connected by weak synaptic contacts with a range of conduction delays. Two neurons activated sequentially by the tutor song will undergo plasticity such that only synapses with the correct delay are potentiated. **f**, Early in tutoring stage. (top) Auditory evoked spiking activity of the model HVC neurons. (bottom) error neuron firing rate (purple) in response to two inputs: a tutor song auditory feature input (dotted line) and weak inhibitory input from HVC (black). During tutoring, Anti-Hebbian learning strengthens HVC inhibitory inputs until the error neuron stops firing. **g**, After tutoring, during vocal practice. (top) Internally driven spiking of model HVC neurons. (bottom) Inhibitory input from HVC (black, negative image of tutor song memory). Practice song auditory feature input (dotted line), including a single large vocal error. Note the error neuron’s response at the time of the error (purple line). **h**, Same as in g but for a vocal production with no errors (i.e. perfect tutor song imitation). **i**, (top) Aligned auditory (orange) and motor (black) spiking activity for 10 neurons during tutoring and song production. (bottom) Cross-correlation of auditory (tutoring) and motor activity (recall), in an example neuron. (**j-n**) Effect of cooling the model HVC network during tutoring. **j**, Axonal conduction delays are increased by cooling, shifting the arrival of presynaptic inputs relative to the auditory-driven postsynaptic spiking. Thus, synapses with shorter axonal path lengths are strengthened during chain formation. **k**, Tutor memory (inverse of negative image) formed with HVC cooled different amounts during tutoring (light grey: no cooling, medium grey: cooling of -5.3 degrees C, dark grey: cooling of -7.1 degrees C). **l**, Dilation of learned tutor song templates in model network (circles) as a function of temperature, and linear regression (slope = 2.39 °C^−1^). Mean syllable data (triangles) taken from Fig. 1k, with S.E.M. **m**, Distribution of axonal lengths in the model HVC chain after tutoring at different HVC temperatures (grey shading same as in panels k and m). **n**, (left) model HVC network also includes a single inhibitory neuron with mutual all-to-all connections. (right) Hebbian learning at all synapses implements winner-take-all interaction between more tutor responsive and less tutor responsive neurons. **o**, Cumulative distribution of signed tutor song selectivity for model HVC excitatory neurons before tutoring (pale color) and after 100 epochs of training during tutoring (dark color). **p**, same as panel o but for model inhibitory neurons.

We modeled this process with a fully connected network of 100 leaky integrate and fire (LIF) excitatory neurons and a single global inhibitory rate neuron. Each HVC neuron forms multiple synaptic connections with each of its post-synaptic partners. These synaptic connections have a spectrum of axonal conduction delays ranging between 1 and 3 ms (Fig. 5e). These values were chosen to match the most frequently observed axonal path lengths associated with synapses in HVC and the estimated conduction velocity of these neurons (most probable axon length ∼0.4mm, velocity 0.187mm/ms, most probable axonal delay ∼2ms^16^). During the tutoring phase, the tutor song is presented to the HVC network as a sequence of 50 auditory inputs that drive sparse sequential activity in the excitatory neurons. Learning between excitatory units in the network is governed by Hebbian plasticity with a symmetric kernel and heterosynaptic competition^50^. The Hebbian STDP kernel ensures that only those synapses active at nearly the same delay as the auditory driven post-synaptic spiking are potentiated (Fig. 5e). This learning rule therefore drives the gradual formation of a synaptic chain in a subset of the excitatory neurons (Fig. 5b) that will progress through its own dynamics at the same speed as the tutor song. This sequence can be reactivated during vocal practice by activating the first neuron in the chain.

The memory of the tutor song content is stored by plasticity at an *effective* inhibitory projection from HVC to an auditory cortical ‘error’ neuron (Fig. 5c) which also receives auditory input representing the song. (HVC projection neurons are not inhibitory, so we envision this inhibition as resulting from HVC directly or indirectly driving activity in local interneurons in auditory cortex not modeled here.) In principle, this auditory input could represent the tutor song using a set of arbitrary features, but for simplicity we think of this input as encoding pitch or sound amplitude (Fig. 5f-h dotted line). Early in tutoring, the ‘error’ neuron is strongly driven by this auditory feature input (Fig. 5f, purple line). However, over the course of tutoring, anti-Hebbian learning at the effective HVC inhibitory synaptic inputs gradually learns a negative image of the tutor song that cancels out the tutor evoked activity.

During vocal practice, the HVC chain is then reactivated and runs autonomously, recalling this negative image (Fig. 5g-h). If the song produced during practice matches the tutor song memory (Fig. 5h), the error neuron is silent. However, deviations of the bird’s vocalization from the tutor memory produce a mismatch between the feature input and the negative image, which can result in temporally localized activation of the error neuron (Fig. 5g), as has been observed in the descending auditory pathway and in VTA^29–31,48,49^. It is notable that in this model, the timing of HVC neural activity during tutoring exhibits auditory responses to the tutor song that are precisely aligned in time with their motor activity during singing (Fig. 5i). The origin of such zero-latency mirroring of auditory and motor responses has long been a puzzle^44,51–55^, but is a natural consequence of our proposed learning mechanism.

This model naturally explains the effect of cooling on song imitation. During the tutoring phase, we simulated cooling by scaling all axonal propagation delays uniformly by a factor ranging between 1.0 and 1.2 (corresponding to cooling of 0 to ∼7 degrees C). The model scaling factors were chosen based on the measured effect of cooling on adult song production^9^. Simulated cooling during tutoring led to a shift in the synapses that were strengthened during learning. Synaptic inputs that normally arrived too early to be strengthened were delayed by cooling and thus arrived closer to the peak of the learning kernel (Fig. 5j). Likewise, synaptic inputs that were normally potentiated were delayed and thus arrived too late to be strengthened. This resulted in a shorter distribution of axonal lengths associated with the synapses that were strengthened during tutoring (Fig. 5m). Thus, when cooling was removed during vocal practice, the learned synaptic chain propagated faster than for the uncooled case, producing a temporally compressed tutor song memory (Fig. 5k-l, slope *2*.39*% °C*^−*1*^). The effect of cooling on tutor imitation in our model closely matches the effect observed in the data (Fig. 5l). This match occurs despite the fact that the key model parameter, the effect of temperature on axonal conduction speed, is not fit to our experimental data, but is rather inferred from measurements of the effect of transient temperature changes on song speed in singing adult birds. This strongly suggests a shared biophysical mechanism^14^ for the control of the timing of song production and the timing of tutor song memory formation and recall.

In addition to naturally explaining the effect of HVC cooling on song imitation speed, the model also explains the effect of tutoring on changes in neural selectivity for the tutor song (Fig. 4i-t). We find that the inclusion of Hebbian learning at the auditory inputs to HVC, and at both the inputs (E-to-I) and outputs (I-to-E) of the global inhibitory neuron (see methods) produces tutor song selectivity. Together this plasticity promotes a winner-take-all dynamic between excitatory neurons: the most strongly tutor-driven excitatory neurons are incorporated into the chain and become more positively selective for the tutor song (winning population); the less strongly driven neurons are inhibited, becoming more negatively selective for the tutor song (losing population) (Fig. 5n). This results in a symmetric shift in the number of positively and negatively selective excitatory neurons in our model (Fig. 5o), similar to the shift found in our neural recordings (Fig. 4i-j). Inputs to the global inhibitory neuron are also strengthened during learning, leading to increased positive selectivity of the interneuron for the tutor song, as observed in our data (Fig. 4o-p).

## Discussion

Our findings support a unified model in which HVC acts both as a clock for motor production and as a temporal scaffold for the storage and recall of the tutor song memory. Consistent with this model, focal cooling of HVC during tutoring led to a compression of imitated syllable speed, and neural recordings revealed a sparse sequential representation of the tutor song and experience dependent increases in tutor song selectivity. Our biophysically grounded computational circuit model shows how these experimental observations can be synthesized into a single coherent framework and suggests a mechanism for storing and reading out the auditory memory content via anti-Hebbian negative image formation. This framework offers a mechanistic bridge between auditory memory formation and error evaluation during vocal practice, tying together long-standing observations of tutor-induced structural plasticity^23,24^, selective auditory evoked HVC responses^12,18–22^ and zero-latency mirroring of auditory and vocal activity^44,51,52^.

Our work raises several further questions about how the tutor memory is stored: what are the cellular substrates and synaptic loci of the hypothesized auditory cancelation used to produce a song evaluation signal; how are sparse, song-selective sequences generated in HVC and how might memories and actions be chunked at the level of discrete syllabic or sub-syllabic units.

These questions relate broadly to work across a diverse set of species and areas from predictive coding in the retina^56^ and negative image formation in the electric fish^57^ to corollary discharge suppression of self-generated sounds in the mammalian^28,58^ and human auditory cortex during speech^59,60^. Addressing these questions will be essential for revealing general principles for the storage and recall of temporally structured experiences.

## ACKNOWLEDGEMENTS

We thank M. Long, D. Qian, J. White and J. Scherrer for comments on the manuscript. We acknowledge helpful conversations with Vivek Jayaraman, and Josh McDermott.

## AUTHOR CONTRIBUTIONS

A.H.B. and M.S.F. conceived the study, designed the experiments and the theoretical framework; A.H.B. conducted the research; A.H.B. performed data analyses and computational modeling with input from I.F. and M.S.F; A.H.B. I.F. and M.S.F. created the figures; A.H.B. and M.S.F wrote the initial draft of the manuscript; A.H.B., I.F. and M.S.F. edited and reviewed the final manuscript; M.S.F. acquired funding; M.S.F. supervised the project.

## DATA AVAILABILITY STATEMENT

Data from this study are available upon request from the corresponding author.

### CODE AVAILABILITY STATEMENT

Code from this study is available upon request from the corresponding author.

## METHODS

### Animals

Male zebra finches (*Taeniopygia guttata*) from the MIT zebra finch breeding facility (Cambridge, MA) were used for all experiments. Birds were maintained in temperature and humidity controlled conditions with a 12hr light/dark cycle. All birds used in this study were isolated from their father at or before 15 days-post-hatch (dph) i.e. before birds had formed a tutor song memory. Prior studies have shown that subsequent tutoring in birds isolated at this age results in successful imitation^4,23,61^. These isolated birds remained co-housed with their siblings and mother until 35 dph, at which point they were singly housed for the duration of the experiment. Animal care and experiments were carried out in accordance with the NIH guidelines and reviewed and approved by the Massachusetts Institute of Technology Committee on Animal Care.

### Methods for cooling of HVC during tutoring

#### Surgical procedures for cooling experiment

Juvenile male zebra finches (35-65 dph) were anesthetized with 2% isoflurane gas before being placed in a custom stereotaxic apparatus. After applying a topical anesthetic (0.1% bupivacaine) and performing a midline incision in the skin over the skull, we made bilateral craniotomies in the skull over HVC using a predetermined distance from the bifurcation of a major blood vessel (the ‘lambda sinus’). The thermoelectric device was lowered until the two silver pads made contact with the dura above HVC. Craniotomies were then sealed with silicone elastomer (Kwik-Cast, WPI) and the device was secured using dental acrylic. The incision site in the skin was closed with a tissue adhesive (VetBond). Analgesic (Buprenorphine or Meloxicam) was administered 30 minutes prior to surgery and for three additional days after the end of surgery.

#### Cooling device

To focally cool HVC during tutoring we designed a thermoelectric device based on prior designs^9,33,34^. Our new device features a modular design which allows its removal after the end of the tutoring process (Extended Data Fig. 1a). A permanent 3-D printed baseplate was cemented to the skull and connected via two small set screws to a removable 3-D printed component housing the cooling element. Song learning can take several weeks after the end of tutoring, so a removable cooling element allows higher throughput of experiments and, critically, allows birds to spend most of the learning process untethered. Two 2×1mm silver pads (0.005in in thickness) were soldered to a miniature Peltier device (Custom Thermoelectric, 00701-9A30-12RU4) and plated with gold to prevent silver toxicity. A thermocouple (K-type, Omega, 5SRTC-TT-K-40-36), used for PID feedback, was affixed to the device with the tip contacting the back surface of one of the two silver pads; the was secured to the pad with thermally conductive paste (Arctic Cooling MX-4). For effective and stable cooling, heat-waste generated by the cooling device was dissipated using a custom, water-cooled, copper heat-sink previously described^33^. Current was delivered to the device using a series of thin, braided copper wires (Cooner Wire, Inc. #CZ-1187), a programmable current source (TDK-Lambda ZUP36-6), and custom software. Following tutoring, the thermo-electric module was removed and the area was covered with an insulating layer of silicone elastomer and dental acrylic. The cooling device was calibrated after surgical implantation by measuring the steady-state temperature simultaneously at the surface of the silver pad and 0.5mm below the pad surface for a variety of pad setpoint temperatures (Extended Data Fig. 1c).

### Tutoring protocol for cooling experiments

Zebra finches can produce accurate imitations after as little as 75s of tutor exposure^62^, but excessive daily tutor exposure impairs imitations^63^. For HVC cooling experiments, we therefore followed an intermediate tutoring protocol in which pupils received 60 minutes of tutor exposure each day for 2-14 days^24^. Juvenile birds were housed continuously in a sound attenuating chamber. During tutoring sessions, the tutor was placed in a small carrying cage and placed in the sound recording chamber next to the pupil for 1 hour. All tutor and juvenile songs were recorded using either Sound Analysis Pro software (SAP)^64^, or custom MATLAB recording software.

#### Cooling during tutoring

During tutoring sessions, HVC was cooled bilaterally using two pads as described above. A previous study found that HVC has a typical temperature of 41C during the day, and 37C at night^35^. Therefore, HVC temperatures were maintained at a temperature of 41C during the day and 37C after lights out. Prior to tutoring, the set point of the PID feedback on the pad surface was changed to the desired temperature, and the brain was allowed to reach steady state temperature for 5 minutes before introduction of the tutor. For as long as the tutor was present, HVC was held at the experimentally imposed temperature (1hr per day). For each individual bird, HVC was held at the same temperature during tutoring but individual birds were arbitrarily assigned to temperature change ranging between ∼ -7 and ∼ +2.5 degrees relative to baseline. The experiment was carried out in 35 birds, of which 18 underwent mild cooling, 8 underwent mild heating, and 9 were control birds in which HVC was maintained at a normal temperature of 41C. Following the end of the tutoring period birds continued to be housed individually and their vocalizations were monitored until they reached 90-120 days-post-hatch (dph), at which point song imitations were evaluated.

#### Cooling analysis

In previous cooling studies studies^9^, the effect of heating on song speed was significantly attenuated relative to cooling, in line with macro-molecular rate theory^65^, and was thus excluded from the analysis. We have likewise excluded the heating condition from our analyses here to facilitate comparison with these prior studies. The fractional change in motifs, syllables and gaps were calculated as has been previously described^9^. The onset and offset times of syllables and motifs were determined using a threshold crossing of sound amplitude. Gaps durations were measured as the time interval between pairs of syllables. The quality of song imitation in HVC-cooled birds was comparable to control birds (Extended Data Fig. 2). Only well imitated elements were analyzed.

Specifically, the ‘dilation’ of an element of the pupil song was defined as the fractional change in the duration of the imitated element, relative to the duration of the element in the tutor song. This quantity was calculated as:

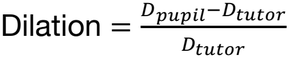

where *D*_*pupil*_ is the duration of a syllable, gap or motif rendition, and *D*_*tutor*_ is the median duration of the corresponding syllable, gap or motif in the tutor song. The same tutor was used for all pupil birds, and tutor song were recorded and analyzed separately for each pupil to control for possible changes in tutor song structure ove the period of the study.

The linear effect of temperature on imitation speed at the syllable, gap, and motif level was assessed by performing a linear regression between HVC temperature change during tutoring, and the mean dilation of each song element. For integrated duration analyses (Extended Data Fig. 3), the durations of all imitated syllables and gaps were summed in both the imitation and tutor template before computing a dilation. For cases in which multiple elements were associated with each individual bird (specifically, all syllable and gap analyses) we used a linear mixed effects model with bird identity as a random effect and temperature as a fixed effect.

The effect of temperature on sub-syllabic structure was assessed using a non-linear time warping algorithm known as the Edit Distance for Real sequence^40^ (EDR). For each imitated element the EDR was computed using the tutor song spectrogram that had the median duration and the pupil spectrogram that had the median duration. We used the EDR function in MATLAB (https://www.mathworks.com/help/signal/ref/edr.html, Signal Processing Toolbox, 2021a) and used a distance threshold of 150, a value selected empirically to produce robust alignments across our data. The linear compression of each motif/syllable were then assessed by performing linear fits of the optimal path through the correlation matrix (Extended Data Fig. 4) and the slope of these fits was analyzed as a function of HVC temperature during tutoring was analyzed using a linear regression described above for durations.

### Methods for neural recordings in HVC

We collected three neurophysiological datasets in HVC of juvenile birds during presentation of tutor and control songs: one using Neuropixels 1.0, one using Neuropixels 2.0, and an additional dataset using functional calcium imaging during free tutoring. The neuropixels datasets were acquired in head-fixed birds while the calcium imaging dataset was acquired in unrestrained birds.

Neuropixels 1.0 dataset: We recorded from neurons in HVC during song playback throughout a 7-9 day period of tutoring (n = 8 birds). The birds were tutored in the mornings in their home cage for 1 hour: live male tutors were placed next to the juvenile in a small carrying cage. Later in the day, birds were head-fixed, and probes were inserted into HVC in a sound attenuated recording rig. HVC recordings were carried out during playback of tutor and control songs.

Neuropixels 2.0 dataset : in our second data set we made recordings in a cohort of birds before tutoring (n=5 birds) and a separate cohort of birds after 5 consecutive days of tutoring (n=7 birds). Birds were tutored in the mornings in their home cage for 1 hour: live male tutors were placed next to the juvenile in a small carrying cage.

Calcium imaging dataset: In the calcium imaging experiments, birds were imaged during live tutoring. Tutoring occurred each day for one week; tutoring sessions lasted for one hour each day.

These datasets appear in the main figures as follows:

Figure 2 contains data from all birds in both the Neuropixels 1.0 and Neuropixels 2.0 datasets, Figure 3 contains the untutored cohort of birds from the the Neuropixels 2.0 dataset, Figure 4 is a comparison of the untutored and tutored birds in the Neuropixels 2.0 dataset. Extended Data Fig. 6 contains data from the calcium imaging dataset.

### Surgical procedures for electrophysiology

Juvenile zebra finches (35-55 dph) were anaesthetized with 2% isoflurane gas before being placed in a custom stereotaxic apparatus. After applying a topical anaesthetic (0.1% bupivacaine) and performing a midline incision in the skin over the skull, craniotomies were made over HVC bilaterally at stereotaxically defined coordinates (2.5mm ML, 0.4mm AP, 45 degrees head angle) and sealed with silicone elastomer (Kwik-Cast, WPI). Head angle was determined from the angle, relative to horizontal, of the flat portion of the skull immediately posterior to the beak. Coordinates are relative to the lambda sinus. Craniotomies were also made bilaterally over Area X, and custom bipolar stainless steel stimulating electrodes^66^, used for antidromic localization of HVC (Extended Data Fig. 5a), were implanted in Area X at stereotaxically defined coordinates (1.5mm ML, 5.4 mm AP, 0 degrees head angle) and secured to the skull using dental acrylic (Flow-it ALC, Pentron Clinical Technology). Finally, a small (3.9mm x 4.55mm x 1.3 mm) stainless steel head-plate with two threaded holes was affixed to the skull using dental acrylic. The incision site in the skin was closed with a tissue adhesive (VetBond). Analgesic (Buprenorphine or Meloxicam) was administered 30 minutes prior to surgery and for three additional days after the end of surgery (Meloxicam). Birds were allowed to recover for at least 3 days following surgery and were then habituated to head-fixation for three additional days prior to recording.

### Extracellular recordings

Probes were lowered through HVC using a micromanipulator (Sensapex) while visualizing antidromically-evoked “hash” to verify targeting. Once in position, the craniotomy was filled with an agarose mixture (0.4g high EEO agarose, Sigma-Aldrich, 0.42g Certified LowMelt Agarose, Bio Rad and 20.5mL PBS) and a thin layer of silicone oil (30,000 cSt, Aldrich) was applied to prevent drying^67^. Electrophysiological recordings were carried out in head-fixed birds using Neuropixels 1.0 probes^42^ (Phase 3A) or Neuropixels 2.0 probes^41^ and acquired using SpikeGLX software (https://billkarsh.github.io/SpikeGLX/). Spikes were sorted offline using Kilosort 2 (www.github.com/MouseLand/Kilosort2) after pre-processing and filtering with CatGT (https://billkarsh.github.io/SpikeGLX/). Clusters were manually curated with Phy2 (https://github.com/cortex-lab/phy?tab=readme-ov-file) to remove multi-unit clusters, noise clusters and duplicates. Waveform characteristics were obtained using Cwaves (https://billkarsh.github.io/SpikeGLX/). Clusters were considered single units if there were little to no refractory period violations. Birds were head-fixed for the duration of recordings using a metal post and swaddled in a foam restraint to prevent excessive movement. Antidromic stimulation was performed using a programmable pulse generator (Master-8, MicroProbes for Life Sciences) and a stimulus isolator (Iso-flex, MicroProbes for Life Sciences). Stimulus pulses had durations of 100 microseconds and used currents between 100 and 200 microamperes. Target regions were identified as those with electrodes exhibiting antidromic “hash”. A unit was determined to be within HVC based on the location of the largest signal in its footprint: i.e., if the electrode with the largest amplitude spike waveform fell within the antidromically defined region of HVC (Extended Data Fig. 5c,d,e).

### Histology

In a subset of birds, we histologically verified the placement of recording electrodes or viral injections. Birds were perfused intracardially with phosphate buffered saline (PBS) followed by a 4% paraformaldehyde solution. Sections (100 µm) were cut on a vibrating microtome (Vibratome), and visualized using an Axioplan-2 fluorescence microscope (Carl Zeiss, Inc).

### Auditory song stimuli for HVC recordings

For electrophysiological recordings, bouts of song were constructed from songs taken from birds in our colony. A single song motif was selected and bouts were assembled with five repetitions of the motif. For songs presented in the Neuropixels 2.0 dataset, a series of 3-7 introductory notes were added at the beginning of the bout. A total of 150-200 motifs were presented in 30-40 overall bouts presented over a period of ∼30 minutes. Bouts of tutor song and control songs were randomly interspersed. Each song presentation was flanked by silent periods of random durations, drawn from a uniform distribution between 3 and 13 seconds. Stimuli were played over a speaker (8010A, Genelec or PDMR5, Pyle) placed ∼25cm from the bird’s head. To properly match the amplitude of song stimuli to realistic tutoring, song stimuli were recorded with a microphone placed next to the head of the bird, and the sound amplitude of playback was calibrated to match that of a live tutor singing directed song at the same location as the speaker (∼75 dB_SPL_ at 25cm).

### Analysis of electrophysiological data

Putative excitatory and inhibitory unit classifications were obtained using k-means clustering of the average firing rate, spike waveform asymmetry and spike width. Spike width was defined as the duration (in milliseconds) between the peak and trough in the average waveform where the peak is the point at which the extracellular waveform reached its maximum and trough is the point at which the average waveform reached its minimum. Spike asymmetry was calculated as the relative height of maximal amplitudes of the regions of the average waveform on either side of the trough^68^.

Average firing rates in example neurons in Figure 2 and Figure 3 are shown with 1ms bins, smoothed with a 20ms moving average.

Peaks and their associated fields were detected using the motif-aligned PSTH for each neuron (5ms bins, smoothed with a moving average with a span of 3). Fields were detected using the MATLAB ‘findpeaks’ function (minimum peak separation of 5ms and a minimum peak prominence of 5Hz for excitatory neurons; minimum peak separation of 15ms and a minimum peak prominence of 8Hz for inhibitory neurons).

For excitatory neurons we assessed the significance of individual peaks using a Monte Carlo simulation procedure: we constructed 10,000 surrogate raster plots for each neuron by circularly permuting spike times independently on each trial. For each surrogate raster, a PSTH was computed and its maximum firing rate recorded. Each detected peak in the real neural data was then compared to the distribution of 10,000 maxima in the shuffled data to compute a p-value. Multiple comparisons were corrected using the Benjamini–Hochberg procedure with a false discovery rate threshold of 0.05. For excitatory neurons, only peaks designated as significant using this procedure were used in the analyses shown in Figures 2 and 3.

We computed neural selectivity as follows:

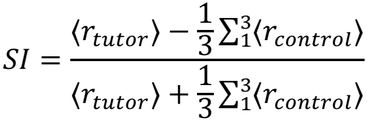

where: ⟨*r*_*x*_⟩ is the mean firing rate during stimulus x. This measure ranges between 1, for a neuron perfectly selective for the tutor song and -1, for a neuron perfectly selective for any/all the control songs.

### Surgical procedures for imaging

Initial surgical procedures were as described above for Neuropixels recordings.

For calcium imaging experiments we used a glass pipette attached to a pressure injection system (Drummond Nanoject II), to make unilateral injections of a virus containing GCaMP6f^69^ (AAV9.CAG.GCaMP6f.WPRE.SV40, addgene), and implanted a gradient refractive index lens (GRIN, 1mm diameter/4mm length, Inscopix) above the injection site. A small durotomy was made at the injection site, and the lens was gently pressed against the brain tissue and secured to the skull using dental acrylic (Flow-it ALC Clear, Pentron Clinical Technology). The incision site in the skin was closed with a tissue adhesive (VetBond). Analgesic (Buprenorphine or Meloxicam) was administered 30 minutes prior to surgery and for three additional days after the end of surgery (Meloxicam).

### In-vivo calcium imaging

As described above, the calcium indicator GCaMP6f was expressed in HVC by intracranial injection of the viral vector. In previous studies, similar viral vectors exhibited tropism specific to excitatory projection neurons in HVC^70–72^. Indeed paired electrophysiology and calcium imaging using calcium sensitive dyes demonstrated that inhibitory HVC cells produce little to no change in fluorescence even during large increases in firing rate^73^. Thus, in practice, neurons included in our datasets are likely excitatory projection neurons. After surgery, we allowed one to two weeks before tutoring to allow for sufficient viral expression. We then cemented the baseplate (Inscopix) and microscope (Inscopix nVista) at a position at which GCaMP expressing cell bodies in HVC were in focus. The data associated with these experiments are shown in Extended Data Fig. 6.

### Tutoring during imaging

Following installation of the microscope, juvenile birds were housed continuously in a sound attenuating chamber. During tutoring sessions, the tutor was placed in a small carrying cage next to the pupil for 1 hour. All tutor and juvenile songs were recorded using custom MATLAB recording software.

### Analysis of calcium imaging data

Spatial and temporal footprints corresponding to putative single neurons were extracted from calcium imaging data using the EXTRACT algorithm^74^. Results were manually curated to exclude noise and low SNR units and spatial footprints were tracked across days using the cellReg algorithm^75^. To determine the significance of firing rate peaks during tutoring we used a shuffling procedure similar to one previously described^76^. For each neuron, we first calculated the average tutor-aligned fluorescence signal. We then generated surrogate average fluorescence traces by uniformly circularly permuting the calcium fluorescence on a trial-by-trial basis. We used 2 x (n / 0.05) surrogates, where n is the total number of neurons, to ensure the number of surrogate shuffled rasters used was appropriate for determining significance at a Bonferroni corrected level of 0.05 s. The p-value for a given neuron was obtained using the frequency with which surrogate datasets generated maxima larger than the original average fluorescence. Peaks in average activity with P < 0.05 (Bonferroni corrected) were considered significant and included in our analysis.

### Computational model

#### Network Model and Learning Implementation

We modeled a recurrent network of 100 excitatory HVC neurons, receiving input from 50 auditory cortical neurons during the formation recall of the auditory memory of a tutor song syllable. We simulated 180ms of activity using timesteps of 0.05ms. Each HVC neuron followed leaky integrate-and-fire dynamics and the membrane potential evolved according to:

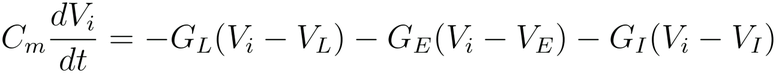

where *V*_*i*_ is the membrane potential of neuron *i, G*_*L*_ = 0.2, *μ*S is the leak conductance, *G*_*E*_ and *G*_*I*_ are the excitatory and inhibitory synaptic conductances, and leak, excitatory and inhibitory equilibrium potentials are: *V*_*L*_ = −60, mV, *V*_*E*_ = 0, mV, and *V*_*I*_ = −70, mV. Neurons in our model spike when their voltage crosses spiking threshold aka *V*_*i*_ ≥ *V*_th_ = −50, mV and are then reset to *V*_reset_ = −55, mV. In the recall phase, threshold crossing in HVC neurons triggers a burst rather than a single spike. When a burst occurs a predefined voltage trajectory occurs lasting 3ms during which the neuron fires 6 spikes.

#### Synaptic Conductances

The excitatory synaptic conductances were modeled as:

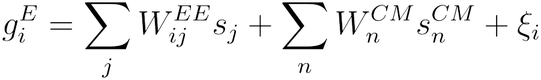

where: 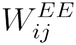 are the recurrent HVC-to-HVC weights, 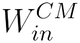 are the weights from auditory inputs. *s*_*j*_ is the recurrent synaptic input from HVC neuron *j* and 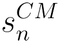 is the synaptic input from neuron *n* in the auditory input area. *ξ*_*i*_ is a noise term from spontaneous spiking, driven by random external activation. The abbreviation CM stands for the caudal lateral mesopallium, an auditory area providing input to HVC^77^ which could potentially play this role.

The inhibitory conductance was modeled as:

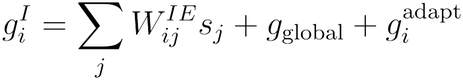

where: 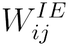 is the weight matrix for inhibitory input from the global inhibitory neuron, *g*_global_ is a global inhibition proportional to the population activity with scaling factor 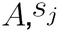, is the recurrent synaptic input from HVC neuron *j* and

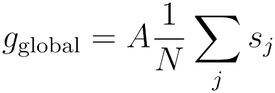

And 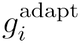 is a spike-triggered adaptation current. The adaptation term 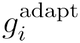 followed spike-triggered dynamics as previously described^44^. After each spike, adaptation conductance increased by 1 and decayed exponentially with time constant *τ*_ada_.

#### Anatomical Constraints on Delays

Each E-to-E synapse in HVC had a synaptic delay between 1 and 3ms, corresponding to an axonal pathlength range of approximately 0.187-0.561 mm based on an estimated conduction velocity of 0.187 mm/ms ^4^. This range was chosen to reflect the most common range of axonal path lengths measured in HVC using electron microscopy reconstructions^4^.

#### Auditory Input

Auditory input to the HVC network representing the tutor song consisted of a fixed sequential pattern of synaptic inputs. Each neuron providing input to HVC produced a single large synaptic input at one time in the tutor song and contacted two HVC post synaptic partners. Each of the 50 auditory inputs was active at a single, non-overlapping time in the song.

A separate signed rate ‘error’ neuron also received a fixed, time varying input representing the tutor song content. This signal was designed to approximate a simple one-dimensional auditory feature, such as pitch or amplitude.

#### Cooling Implementation

To simulate HVC cooling during the tutoring phase, axonal propagation speed was slowed by multiplying synaptic delays by a constant factor between 1.0 and 1.2. After training the synaptic delays were returned to their original values.

#### Learning Rule

Synaptic plasticity was implemented using a symmetric Hebbian spike-timing-dependent plasticity (STDP) rule as previously described ^44^:

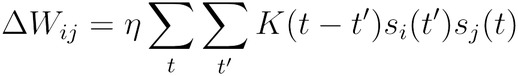

where *η* is the learning rate and *K*(*t*) is a symmetric learning kernel defined as:

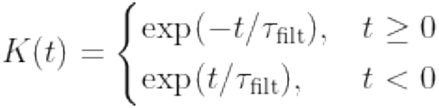

with *τ*_filt_ = 1, ms giving a total width of 2ms.

Synaptic weights were constrained to remain within [0, *W*_max_] with *W*_max_ = 0.04424. This value was set to ensure that the speed of recall matched that of the input under conditions of no cooling and was the only parameter chosen to set the speed of dynamics. Synaptic scaling was implemented to prevent runaway growth by penalizing deviations of column and row sums of *W* from target values as described^44^.

During learning, presynaptic spikes were shifted by the axonal delay plus an additional 20 time steps (1 ms) to account for the postsynaptic voltage lag caused by membrane and synaptic filtering. This offset aligned the learning rule’s timing with the expected peak postsynaptic response. Both delays were scaled by the same amount during tutoring in line with recent modeling work^3^. Because synaptic integration time has a Q10 similar to that of axonal propagation^15^ this additional 1ms delay was scaled by the same factor during tutoring.

#### Additional plasticity

Auditory synaptic inputs to HVC as well as recurrent excitatory to inhibitory synapses (*Wie*) and inhibitory to excitatory synapses (*Wei*) were updated via Hebbian learning in which correlated activity strengthened excitatory synapses and weakened inhibitory synapses. We imposed a hard constraint on the sum of the weights for each type. This competitive normalization prevents runaway growth or weakening . This plasticity established lateral inhibition and supported a winner-take-all mechanism, promoting competition among excitatory neurons producing positive and negative selectivity.

### HVC-to-error neuron synapses

Synapses from HVC excitatory neurons to the error neuron (e.g. in Avalanche) were updated according to an anti-Hebbian rule based on the correlation between the postsynaptic error signal and presynaptic spikes. The weight update was:

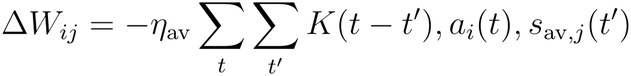

where *η*_av_ is the learning rate, *a*_*i*_(*t*) is the firing rate of the avalanche neuron at time *t*, and *s*_av,*j*_(*t*′) is the synaptic input from HVC neuron *j* at time *t*′. The subscript av refers to Avalanche.

The learning kernel *K*(*t*) is the same symmetric kernel described above.

Updated weights were capped at a soft maximum *W*_max_ and thresholded at zero:

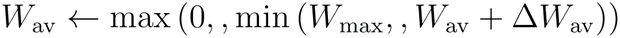

### Inhibitory-to-Excitatory synapses

Synapses from inhibitory neurons to HVC excitatory neurons were updated according to a Hebbian learning rule:

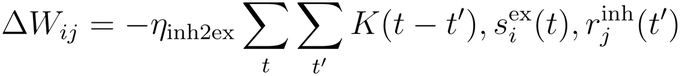

where *η*_inh2ex_ is the learning rate, 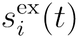 is the synaptic input from excitatory neuron *i* at time *t*, and 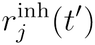 is the firing rate of inhibitory neuron *j* at time *t* ^*′*^.

The learning kernel *K*(*t*) is the same symmetric kernel described above.

Weights were bounded between 0 and 0.3, and renormalized to maintain a consistent total inhibitory input.

### Excitatory-to-Inhibitory synapses

Synapses from HVC excitatory neurons to inhibitory neurons were updated according to a Hebbian learning rule:

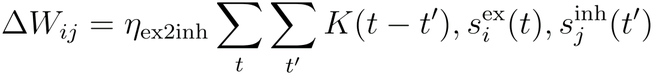

where *η*_ex2inh_ is the learning rate, 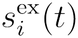 is the spike train of excitatory neuron *i* at time *t*, and 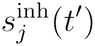 is the synaptic input to inhibitory neuron *j* at time *t* ^*′*^.

The learning kernel *K*(*t*) is the same symmetric kernel described above.

Weights were bounded between 0 and 0.1, and renormalized to maintain a consistent total excitatory input to inhibitory neurons.

### Auditory HVC input synapses

Synapses conveying auditory input to HVC neurons were updated according to a Hebbian rule:

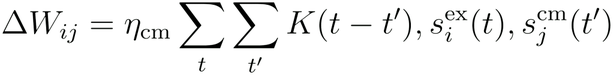

where *η*_cm_ is the learning rate, 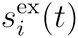 is the spike train of HVC excitatory neuron *i* at time *t*, and 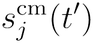 is the synaptic input from CM neuron *j* at time *t* ^*′*^.

The learning kernel *K*(*t*) was as described above.

Weights were capped at a maximum value 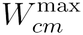 and thresholded at zero.

### Recall Phase (Vocal practice)

After training, we assessed the performance of the learned model. First, leaky integrate-and-fire (LIF) neuronal dynamics were replaced with leaky integrate-and-burst (LIB) dynamics. Second, auditory inputs were removed, and a single ‘auditory’ input, from the beginning of the tutor motif, was activated to trigger intrinsic propagation of the HVC chain^78^. All synaptic weights were fixed during this phase.

With no additional modifications, the HVC chain can propagate on its own, but more slowly than the tutor sequence. The speed of HVC chain propagation is determined by at least two factors: 1) axonal propagation delay and 2) synaptic integration time. Synaptic integration depends on synaptic strength. Thus, we scaled the HVC recurrent weights by an empirically determined factor of 1.95, to ensure that the learned chain runs at the same speed as the tutor evoked sequence. This factor was computed only using the zero temperature change condition and was not adjusted separately for different temperatures.

To quantify temporal compression of the learned tutor song template in the model we measure the dilation of the learned sequence relative to its duration during tutoring. Specifically, we measured the duration from the time of burst in the first neuron in the chain to the burst in the last neuron in the chain and compared it to the corresponding interval during tutoring

Note that our model explains why the magnitude of the effect of cooling on the speed of imitation (2.39% per °C in the model, and 2.65 ± 0.51% °C^−1^ for the syllable data) is slightly less than the magnitude of the effect on the speed of adult song (-2.88% per °C). This occurs even though we used the effect on the adult song to set the speed dynamics in the model during cooling. This difference follows from the asymmetry between speeding up a process by a factor of s and slowing down a process by a factor of s. For example, to achieve a dilation in our experiment of - 50% (speed-up of the imitation), one must slow the neuronal dynamics (i.e. axonal propagation), by a factor of 2.0. In the singing adult bird, this same manipulation would produce a slowing of song and a dilation of 100%. Mathematically, slowing a process by a fractional amount s, corresponds to scaling the duration by s; in the case of the singing bird this produces a dilation of 100*(s-1). In the case of song imitation, this same manipulation leads to a corresponding dilation of 100*((1/s)-1). This asymmetry becomes pronounced for large temperature changes but remains relatively modest over the range of cooling manipulations used in our experiments (s ∼ 1.2 at the coldest temperature).

We assessed selectivity in our model in an analogous way to our neural recordings. We computed the mean number of spikes in the middle of learning (epochs 100 to 150) as well as during a pre-learning baseline period (50 epochs run on the initialized network with no learning). We also computed a pre-learning baseline period for a non-tutor song by randomly shuffling neuron identities in the tutor pre-learning period. This shuffling simulates responses to a novel song with matched statistics. Selectivity was then computed as:

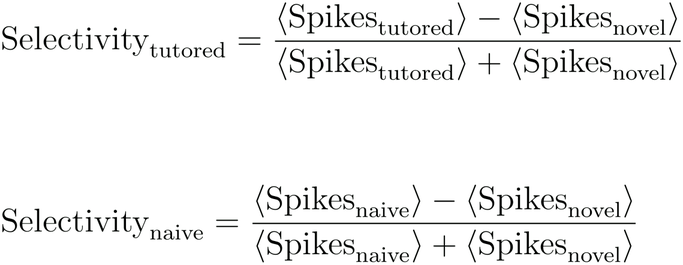

## EXTENDED FIGURES

**Extended Data Fig. 1.**
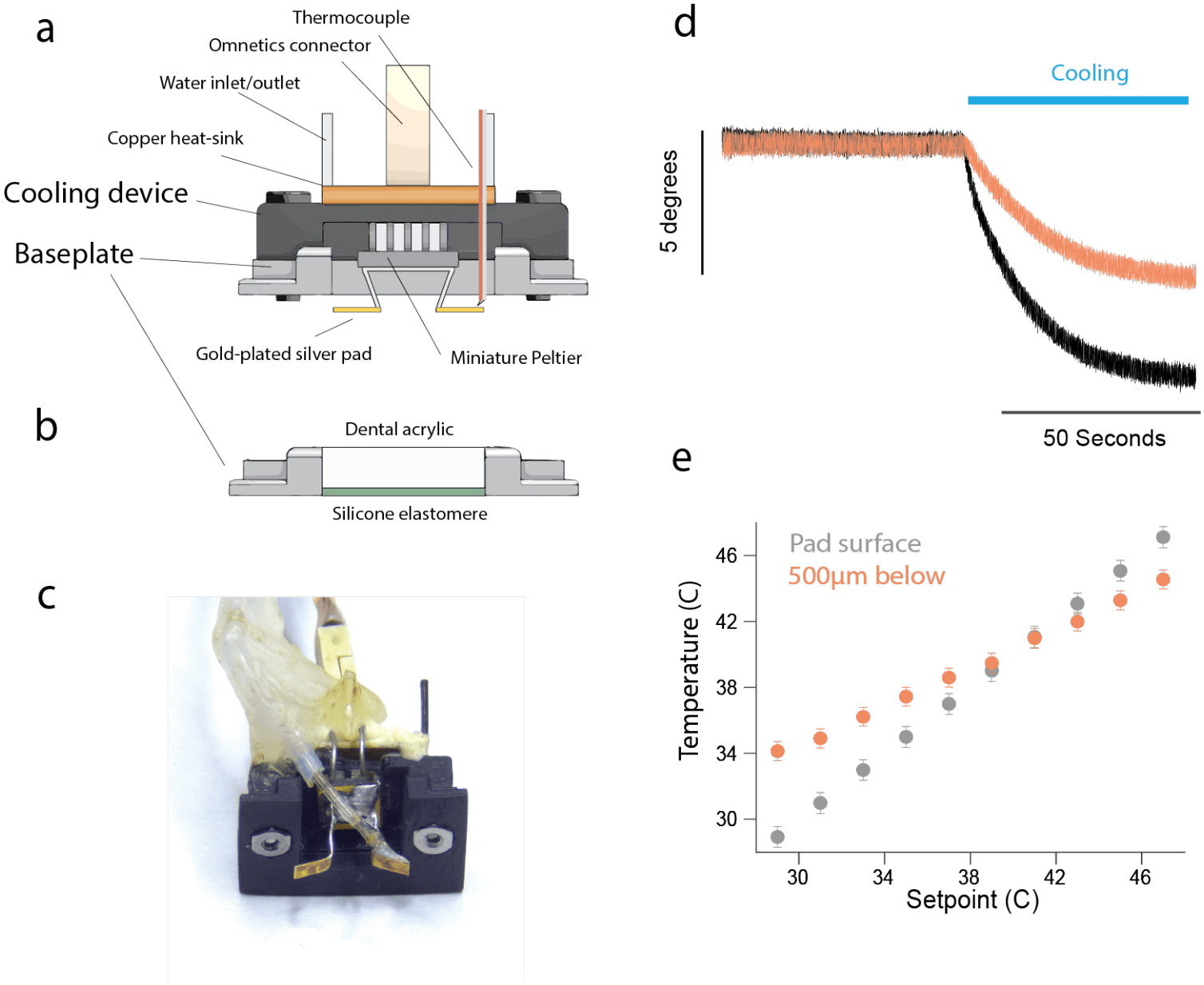
Modular cooling device used for cooling HVC. The assembly is composed of two pieces: a baseplate and a thermo-electric cooling device that are both attached to the bird’s head during approximately one week of tutoring The device is removed from the baseplate after the tutoring period so that it can be reused for other experiments, and to allow birds to remain untethered during the several weeks-long learning epoch following tutoring. **a**, Cooling device attached to baseplate, shows water-cooled heatsink, miniature Peltier cooling element, and thermocouple for measuring cooling pad temperature for real-time temperature PID (proportional-integral-differential) feedback control. Inset shows photograph of assembly. **b**, Baseplate after removal of cooling device. **c**, Photograph of assembled device. **d**, Temperature change at pad surface (black) and in HVC (500*µ*m below brain surface, orange). **e**, Measurement of steady-state HVC temperature (orange) and pad temperature (black) as a function of controller setpoint.

**Extended Data Fig. 2.**
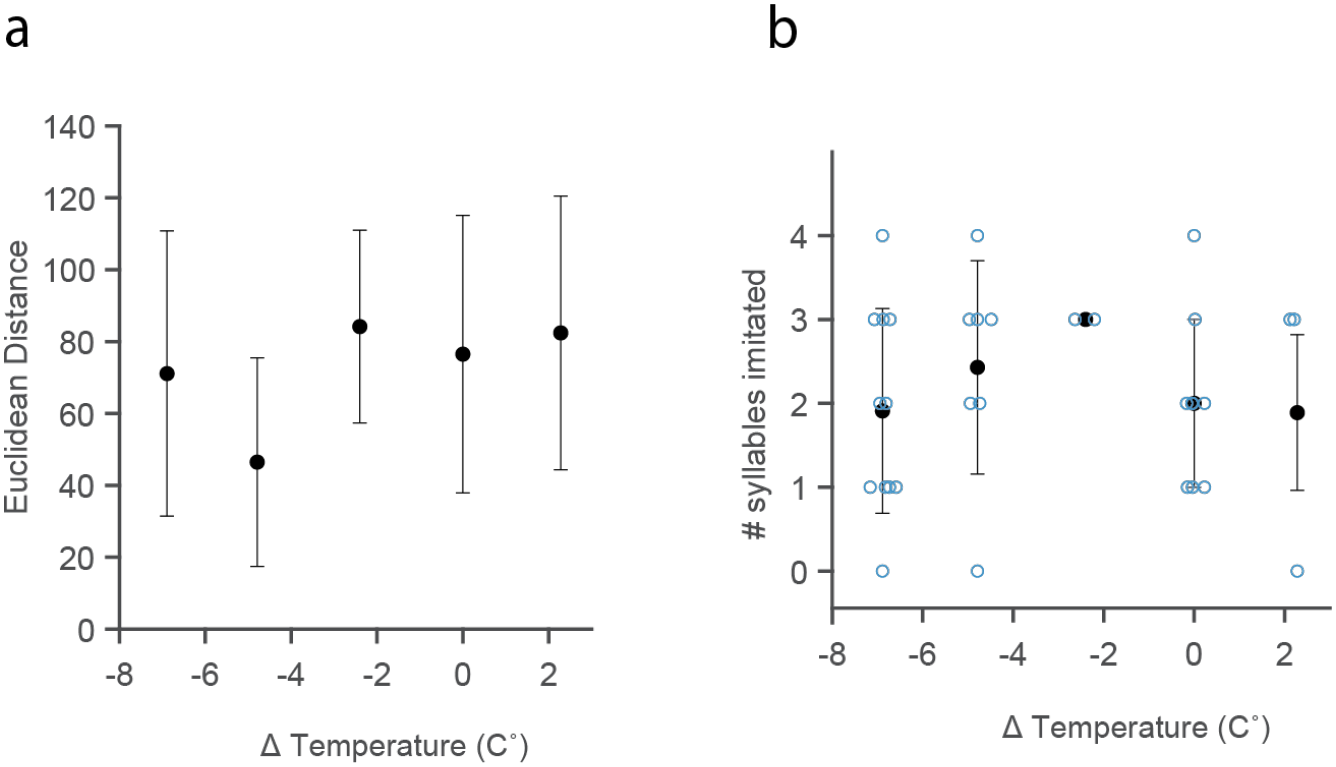
Cooling during tutoring does not affect song imitation quality. **a**, Mean Euclidean distance between imitated pupil syllable spectrograms and corresponding tutor syllable spectrograms after time warping (see Methods), as a function of HVC temperature during tutoring. (Note that higher Euclidean distances correspond to poorer imitations.) Error bars show standard deviation for each temperature condition. If cooling during tutoring produced poorer imitation, the data points would be higher at cooler temperatures. This is not observed. **b**, Number of syllables imitated by all birds as a function of HVC temperature during tutoring. Mean and standard deviation are shown for each HVC temperature condition (black filled circles). Individual bird data points are shown as blue hollow circles. Note again that birds imitated similar numbers of syllables (out of a maximum of four) at all temperature conditions.

**Extended Data Fig. 3.**
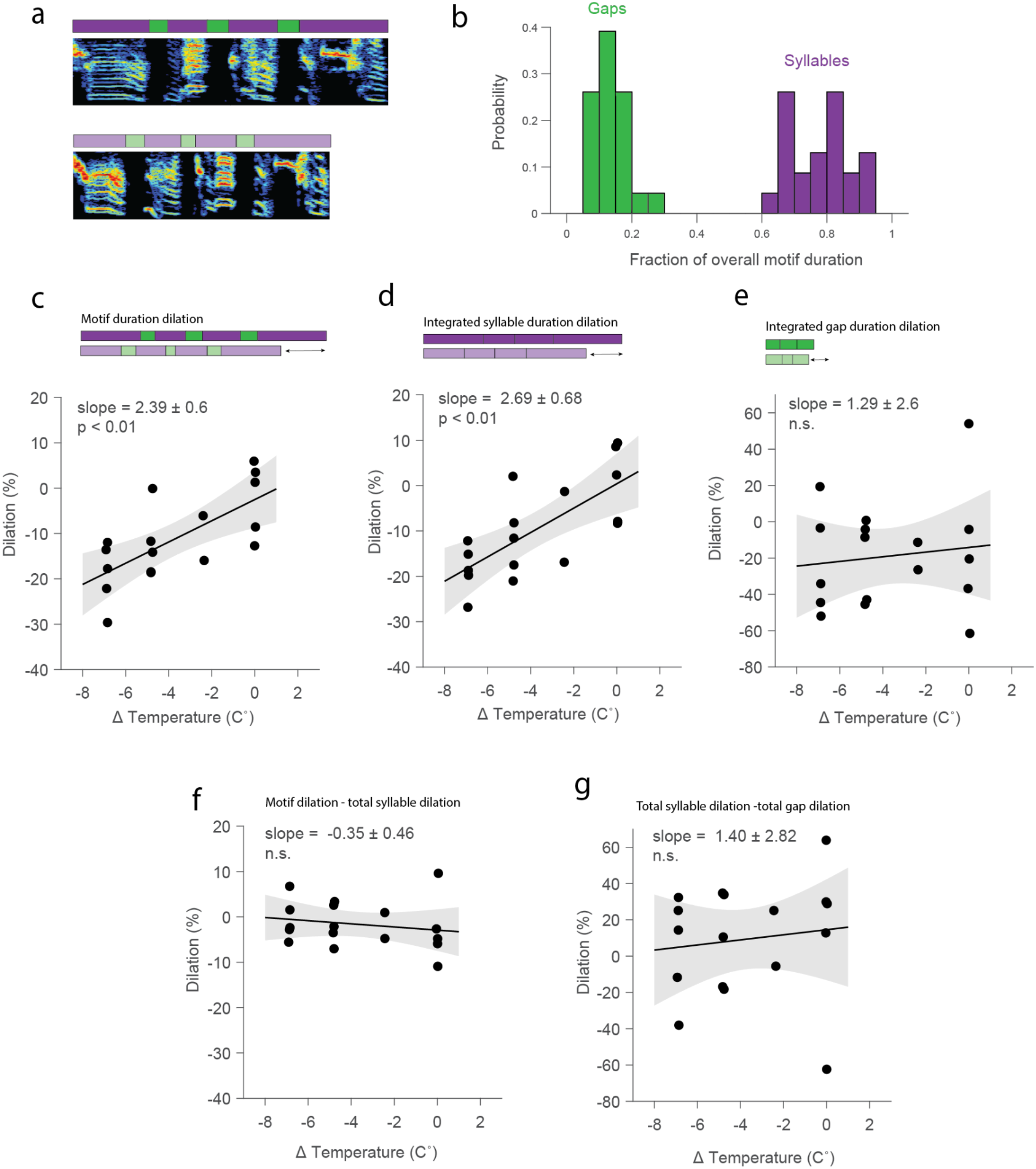
Effect of cooling on gap vs syllable durations. The analysis of gap durations in Fig 1 reveals that the effect of HVC cooling on gap durations is not significantly different from zero, and appears smaller than the effect on syllables. Here we show a more sensitive analysis, that uses the sum of all the gaps durations in a song, to produce a better estimate of gap dilation. **a**, Example spectrograms for a tutor motif (top) and pupil imitation (bottom) with syllable and gap segments highlighted above in purple and green, respectively. **b**, histogram showing the fraction of overall motif duration accounted for by gaps (green) and syllables (purple). **c**, Dilation of imitated motif durations as a function of HVC temperature during tutoring (same as in Fig. 1i). **d**, Dilation of the sum of syllable durations within imitated motifs as a function of HVC temperature. Note that the effect of cooling on integrated syllable duration is greater than the effect on motifs, consistent with a smaller effect on gap durations than syllable durations. **e**, Dilation of the sum of gap durations is not significantly different from zero. **f**, Difference of motif dilation and the sum of syllables dilation for each bird. The slope is not significantly different from zero. **g**, The difference in the dilation of the sum of the syllables and dilation of the sum of the gaps for each bird as a function of HVC temperature. We conclude that we do not have the statistical power to say whether gaps are dilated significantly less than syllables. This leaves open the possibility that gaps are also affected by cooling during tutoring but that we are unable to detect this effect in our data.

**Extended Data Fig. 4.**
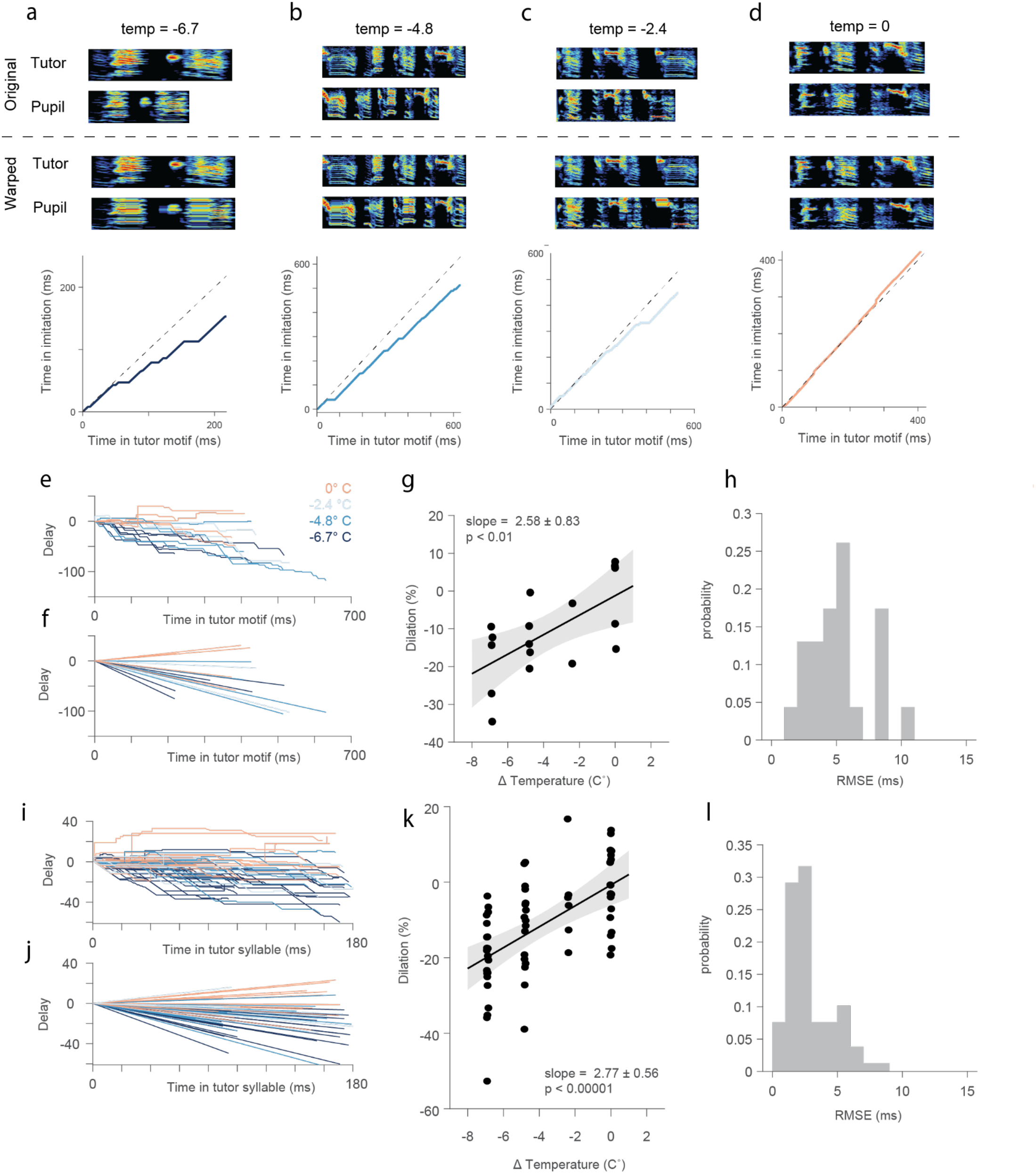
Effect of cooling on fine temporal structure of motifs and syllables. **a**, (Top) Example spectrograms of the tutor motif and pupil imitation for a pupil bird with bilateral HVC cooling by ∼6.7 degrees during tutoring. (middle) Same example spectrograms after warping. (Bottom) Plot showing optimal temporal alignment path of tutor motif and pupil imitation using the edit distance on real signals (EDR). Unity line shown for reference (dotted). **b-d**, same as in a, but for three other HVC temperature conditions. **e**, Deviation of observed time warping alignment from the unity line for all motifs. **f**, Linear fits for each deviation path in e, (intercepts removed for visualization of slopes). **g**, Slope of lines in panel f for each syllable. **h**, Histogram of root-mean-square-error (RMSE) in milliseconds for linear fits to data in e (median RMSE 5.13 ms). **i-l**, same as e-f but for individual syllables (median RMSE 2.46 ms). We conclude that the effect of cooling on imitation is largely uniform throughout motifs and syllables.

**Extended Data Fig. 5.**
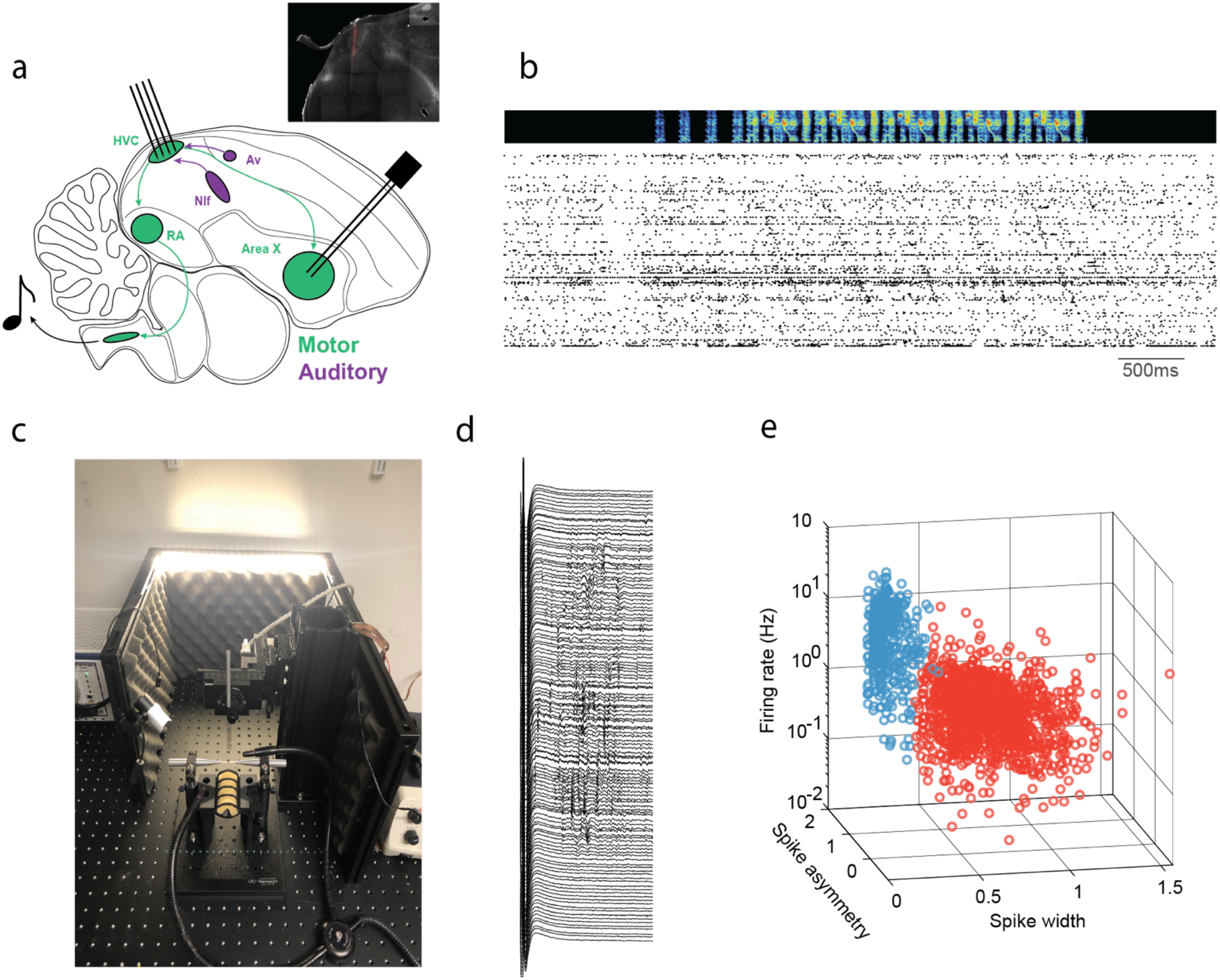
Electrophysiological recording methodology. **a**, Diagram showing song motor areas and auditory areas that interact with HVC. Neuropixel recordings were carried out in HVC; HVC borders were identified using antidromic stimulation from Area X. (inset) Histology showing Neuropixels electrode track in HVC (electrodes coated with DiI). **b**, Simultaneously recorded HVC units (n = 248 neurons) in an example bird during a single bout of tutor playback. Units are sorted by the timing of their peak motif-aligned average firing rate. **c**, Picture showing head-fixation set-up and acoustic isolation chamber used in HVC recordings with cover removed. **d**, Example of antidromic hash used to identify HVC borders. Each trace shows the voltage of a single Neuropixels electrode in a 30ms window immediately following antidromic stimulation. Traces are ordered by depth. **e**, Scatter plot showing mean firing rate, spike asymmetry and spike width (see methods) for all recorded units (n = 4764 in 20 birds). Units are colored according to a K-means clustering (K = 2) with putative inhibitory units shown in blue and putative excitatory units in red. This same color code is used throughout the figures.

**Extended Data Fig. 6.**
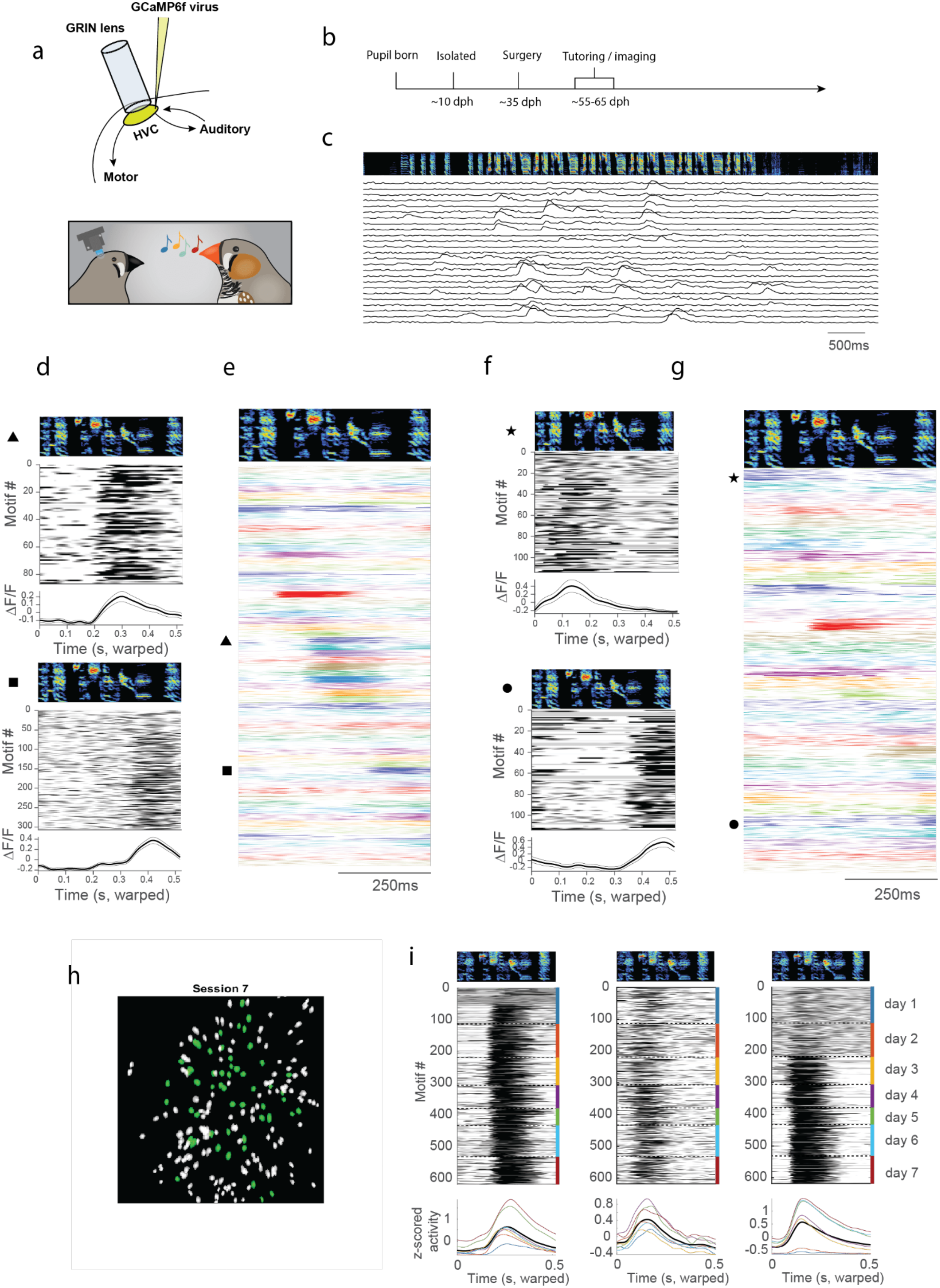
Calcium imaging of HVC neurons during tutoring. **a**, Diagram showing strategy for imaging HVC neurons during tutoring of freely behaving juvenile birds, using a 1-photon miniscope. **b**, Experimental timeline for surgery and tutoring/recording. Viral injection and lens implant occurred at time of surgery. **c**, Simultaneously recorded HVC activity in an example bird during a single bout of tutoring (not averaged). Traces show inferred delta F/F for individual neuronal footprints obtained using the Extract algorithm^74^ (see methods). **d**, Two example tutor responsive units recorded in juvenile HVC during many bouts of natural tutoring. For each neuron, calcium activity during all tutor song motifs is shown (middle) as well as average tutor-song-aligned calcium activity (bottom). **e**, Calcium activity for tutor song-modulated HVC units from a different example bird over one week of tutoring. Each row shows activity during a single motif and each unit is shown in a different color. Units are sorted by the time of their peak activity. **f,g**, Same as **d** and **e**, but for units in the same bird recorded on the very first day of tutoring. **h**, Extracted neural footprints on the seventh day of tutoring. Footprints tracked (see methods) across all seven days of tutoring shown in green. **i**, Three example units tracked across seven days of tutoring, as in **d** and **f**. Rows associated with different days indicated by color bars at right. Z-scored calcium fluorescence shown at the bottom with means for each day shown in a different color and overall mean shown in black. Note stable timing of activity across days.

